# Spatial avoidance and escape suppression in golden shiner shoals, with no detectable microplastic effect

**DOI:** 10.64898/2026.12.17.774896

**Authors:** Preston C. Pennington, Melissa C. Schindler, David A. Hernandez, Michael J. Louison, Anthony I. Dell

## Abstract

Animals that live in groups face predators repeatedly, and the need for a costly escape response should weaken as a threat proves harmless. How this weakening unfolds and recovers, and whether pollutants alter the response, are less well described for fish swimming freely in groups than for restrained or solitary individuals. We presented shoals of three juvenile golden shiners (*Notemigonus crysoleucas*), exposed for 15 days to microplastic fibres, fragments, both, or neither, with six looming stimuli, expanding dark discs that imitate an approaching predator. Five looms were presented ∼3 min apart and a sixth after a 10-minute pause, to test whether the strength of the response recovered once the threat was withheld. Automated image-based tracking followed every fish throughout. Every loom produced a brief, significant increase in swimming speed, and fish that startled slowed to their undisturbed speed in a median of 15 s (interquartile range 7 to 36 s). From 40 to 100 s after the loom, fish that responded were still slower than before the loom, the more so the faster they had responded. Startling declined across the first five looms, with the proportion falling from 0.36 to 0.27 (escape suppression), and shoals moved away from the stimulus (spatial avoidance). After the pause, startling at the sixth loom showed no clear recovery from the fifth loom, and the shoals tended to move back towards their position at the first loom, but no further than expected from their drift towards the stimulus before the looms began. Plastic treatment had no detectable effect on any of the 20 behavioural measures, and the four treatment groups did not separate in multivariate space, although the design could detect only differences of about one standard deviation. Whether escape suppression and spatial avoidance recover at different rates remains unresolved.

## Introduction

Escape responses are among the most consequential behaviours of fishes (Domenici, 2010). A fish that ignores an approaching predator risks predation; however, one that startles at every perceived threat depletes energy and narrows the feeding window (Lima and Dill, 1990). Since both errors are costly, escape should be influenced by experience, lessening when a stimulus repeats without consequence (Magurran and Girling, 1986) and strengthening with experience of an approaching predator (Dill, 1974b). Decreased response to repeated harmless stimuli is called habituation, and a habituating response does not decline indefinitely but levels off at a low baseline and recovers when the stimulus is withheld (Rankin et al., 2009).

The escape response of fish to a visual threat is well characterized when the expanding image of an approaching predator triggers a prey response (Dill, 1974a), and the fish responds with a rapid bend and acceleration away from the predator or stimulus (Domenici and Blake, 1997). When an expanding dark disc, or loom, is shown repeatedly, escape becomes less likely (Fotowat and Engert, 2023). Many of these studies test individual fish rather than shoaling groups, and in schools of golden shiners ( *Notemigonus crysoleucas*), startles spread from fish to fish (Rosenthal et al., 2015; Sosna et al., 2019), and in shoals of other species escape has been triggered with a simulated attack or a looming stimulus (Herbert-Read et al., 2015; Hein et al., 2018). Kuruvilla et al. (2023) presented golden shiners, alone and in groups of up to 16, with five looms 3 min apart and found that the proportion of fish that startled fell across repeated looms, but whether startling recovers once the looms stop remains unclear.

During the time between approaches, whether by a predator or by a loom that simulates one, fish can avoid the location of the threat, and this spatial avoidance is likely part of anti-predator behaviour (Werner et al., 1983). Fish can also swim less after a threat, and reducing activity under predation risk is widespread in prey (Lima and Dill, 1990). Responsiveness and position need not change together, though, since a fish could become less likely to startle (escape suppression), while still avoiding the area of the stimulus, or return to a former position while remaining unresponsive. To separate the two responses, we tracked the fish across a series of looms and then withheld the stimulus long enough for any potential recovery to appear. Any of these components could also be altered by pollutants, which in fish are known to change predator avoidance and social behaviour (Scott and Sloman, 2004).

Microplastics are one such pollutant and are now found in freshwater fish across a wide range of ecosystems, and laboratory exposures have reported changes in swimming activity, behaviour, and metabolism in some species (Chen et al., 2020), including fish fed polystyrene nanoplastics through a food chain (Mattsson et al., 2015). These effects are inconsistent, however, and meta-analyses find effects that vary in size and direction (Hossain and Olden, 2022; Salerno et al., 2021). Some of this inconsistency may reflect exposure that is hard to verify, and variation among individuals that is large relative to any treatment difference (Nanninga et al., 2021). Schindler et al. (2025) found that, with the same species and exposure treatment, there was no effect on swimming endurance or body condition, and a study in bluegill found that fish learned to avoid striking at microplastics, with no later change in swimming performance (Cannon et al., 2025).

Few studies, however, have examined how microplastic exposure affects behaviour under predation risk (but see McCormick et al., 2020), so this study had two aims. First, to describe how golden shiner shoals respond to a repeated looming stimulus, how startling, position, and swimming speed change across looms, and whether startling and position recover after a pause. Second, to test whether short-term exposure to microplastic fibres, fragments, or both alters that response. We predicted that (1) fewer fish would startle across the first five looms, and startling would recover at least partly after the pause, as expected of habituation; (2) the shoals would move away from the stimulus, and this spatial avoidance would recover at a different rate from escape suppression; and (3) fish that responded to a loom would then swim more slowly. If microplastic exposure impaired the sensory or locomotor function on which escape depends, exposed fish should startle less, or escape more slowly, than unexposed fish.

## Methods

### Fish and Microplastic Exposure

The study was carried out at the National Great Rivers Research and Education Center (East Alton, Illinois, USA). The fish, the holding tanks, and the microplastic exposure were shared with Schindler et al. (2025), who tested other fish from the same tanks. In March 2023, 1000 juvenile golden shiners (*Notemigonus crysoleucas*) were obtained from a commercial supplier (Welpman Springs Hatchery, Stover, Missouri, USA). After a week in one of two 1000 L stock tanks, about 500 fish in each, 400 fish were haphazardly distributed among 40 holding tanks of 38 L (glass aquaria of 50.8 × 25.4 × 30.5 cm from Carolina Biological Supply, Burlington, North Carolina, USA), ten fish per tank, each with a 2.5 cm air stone (AQUANEAT, Madison, Wisconsin, USA), supplied through a manifold by a 50 W pump (Pentair, Twickenham, London, UK), and a hang-on-back filter (Hagen AquaClear 30, Montreal, Quebec, Canada). Tanks held dechlorinated water at 18.8 to 20 °C, read on a digital thermometer in each tank (AQUANEAT), under LED strip lights of 6500 K (Environmental Lights, San Diego, California, USA) on a 12:12 h light:dark cycle, and fish were fed 0.18 g of 1 mm red sinking pellets (Aquarium Foods, Inc., Fresno, California, USA) once a day (Schindler et al., 2025). Each tank was assigned to one of four treatments, ten tanks per treatment: fibres shed from red nylon rope (hereafter fibres), fragments of red polyethylene terephthalate bottles (hereafter fragments), both particle types together, or a control. Fragments were made by blending the bottles (Bulk Apothecary, Aurora, Ohio, USA) on the highest setting of a blender (Vitamix VM0103, Vitamix, Cleveland, Ohio, USA) and passing the pieces through a stack of Fieldmaster sieves (Sciencefirst, Yulee, Florida, USA) with openings of 250, 125, and 63 µm (US standard No. 60, 120, and 230), keeping every piece below 5 mm that did not pass the 63 µm sieve. Fibres were made by cutting the rope (SGT Knots, Statesville, North Carolina, USA) into lengths under 5 mm with snips (Fiskars, Middleton, Wisconsin, USA), rinsing them, and sieving them in the same way (Schindler et al., 2025). The particles were then dried for at least 24 h at 35 °C and 20% humidity in an environmental chamber. Both particle types were red, to match the food and to distinguish them from background contamination.

Exposed tanks received 0.06 g of plastic a day with the food (0.03 g of each type in the combined treatment), about 1.6 mg/L a day at the nominal tank volume of 38 L, and control tanks received food only (Schindler et al., 2025). Laboratory exposures commonly exceed field concentrations by orders of magnitude (Ockenden et al., 2021), and by mass, our nominal daily input was about 330 times the mean concentration of plastic measured in the Austrian Danube (4.8 µg/L; Lechner et al., 2014), although the concentration in the water was not measured. Visible plastic was siphoned from the exposed tanks on a rotation that reached each tank about every 4 days from 10 to 22 April, and fibres caught on filter intakes were removed, whereas control tanks were siphoned only during 10% water changes. Most fibres floated and were taken up by the filters, whereas most fragments settled to the tank bottom. Exposure started on four tanks a day, one per treatment, over ten days from 7 April 2023, so that every tank was later tested after 15 days of exposure. The last dose was given a day before the trial. Fish used in the arena trials were 53.7 ± 4.5 mm long and weighed 1.1 ± 0.4 g (mean ± SD, N = 237), and were euthanized after the trial finished.

### Arena Trials

After exposure, two shoals of three fish from the same tank were tested simultaneously, each in a circular arena about 23 cm in diameter set inside a larger glass tank, a 45 cm cube (Tideline, Hanahan, South Carolina, USA), lit from below by an infrared backlight (Smart Vision Lights, Norton Shores, Michigan, USA). Each arena held water about 5 cm deep from the holding tank of the shoals, and so at the holding temperature (Figure 1). Four tanks, one per treatment, were tested on each of ten days between 22 April and 1 May 2023, and the order of the treatments rotated from day to day. In total, 79 shoals (237 fish) were tested, one tank (both particle types) having only five fish left at testing, too few for two shoals, and 78 of these (234 fish) produced usable tracking data. The looming stimulus, an animation made with the R package loomeR (Carey, 2019), was a dark disc shown on a tablet at one wall of the arena, expanding over about 9.9 s at a rate that imitates a predator approaching at a constant 500 cm/s (Kuruvilla et al., 2023). Each trial began with about 10 min of undisturbed recording, followed by five looms 190 s apart (Figure 1C) and a sixth loom 610 s after the fifth, giving a pause of about 10 min. We refer to the five closely spaced looms as looms A to E and to the loom after the pause as loom F. The start and full expansion of every loom were logged from the StreamPix video recording of each arena, except in one trial (tank 15, arena 1), which had no log entry. The loom times of that trial were rebuilt from the simultaneous recording of the other arena of the same tank, with the lead between the two tablets set to the value that maximized the escape response of the shoal in that trial. The logged times were checked against the fish. In all 77 trials with logged times, the shoal sped up more at the logged times than at randomly chosen times in the same recording, by more than 2 standard deviations of the random-time increases in 75 trials. In 73 of the 76 trials with a clear response, the speed response lined up best within 1 s of the logged full expansion (median 0.25 s before the logged time).

**Figure 1.**
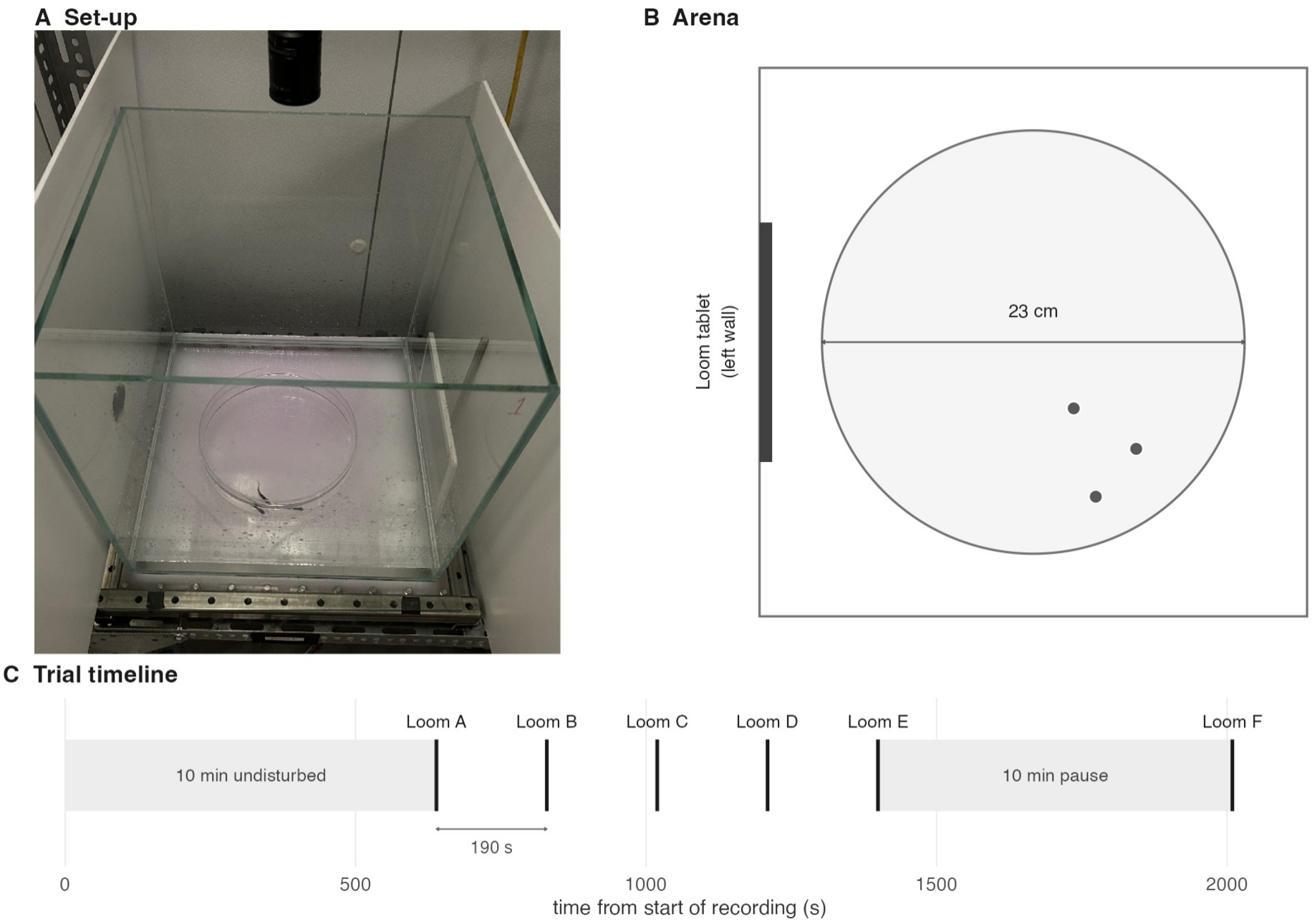
Experimental setup. (A) Circular arena inside a square glass tank, with the camera above and the tablet showing the looming stimulus on one wall. (B) Diagram of the arena as seen by the overhead camera, with three golden shiners and the looming stimulus on a tablet. (C) Trial timeline: 10 min of undisturbed recording, five looms (A to E) 190 s apart, a pause of about 10 min, and a sixth loom (F).

### Tracking and Behavioural Measures

Each fish was tracked at 20 frames per second for about 35 min using EthoVision XT (Noldus Information Technology, Wageningen, The Netherlands), an automated image-based tracking system, and identities were then checked and corrected by hand. Positions were converted into each arena’s own frame of reference by fitting a circle to the circular region the shoal occupied (the tracked area, on average 22.4 cm across, or 4.2 body lengths), so measurements could be pooled across trials despite small differences in camera placement. Speed, acceleration, nearest-neighbour distance, and convex hull area were expressed in body lengths (BL/s, BL/s², BL, and BL²), following Kuruvilla et al. (2023), using the mean length of the three fish in each shoal. We recorded 20 behavioural measures, ten describing the undisturbed period before the first loom and ten describing each loom (Table 1). The undisturbed-period measures leave out the first 60 s of the recording, when the fish were most active (a fish exceeded 10 BL/s in 50% of 15-s windows in that minute, against 1.6% of windows from then until the first loom). Burst, escape speed, and acceleration were taken as 99th percentiles of the values of the three fish together. Over the undisturbed period, a 99th percentile captures the fastest movement without being driven by single frames, but the 3.3-s loom window holds about 201 values (67 frames for each of the three fish), so there the 99th percentile is the third-highest value, and escape speed and acceleration rest on the two or three fastest frames. Acceleration is the change in speed between consecutive frames, 0.05 s apart, and most startles (74%) went from below 5 BL/s to above 10 BL/s between one frame and the next, so at 20 frames per second burst and escape acceleration are coarse measures that do not resolve the rapid bend and acceleration that begin an escape. After correction, a search for frames on which reassigning identities would at least halve the combined movement of the three fish and reduce that movement by at least 0.5 BL found 61 candidate exchanges in 45 h of tracking, and none of the three that fell within the window used to score startles (Table 1) was classified as a lasting exchange (two were brief detection errors, and one could not be classified). Removing the 38 of 407 startles in which every frame above 10 BL/s lay on or next to a doubtful tracking frame (a detection failure, an interpolated speed, two fish on the same coordinates, or a candidate exchange) left the estimated decline in startling nearly unchanged (Table S1).

**Table 1.** The 20 behavioural measures. Undisturbed-period measures run from 60 s after the start of recording to the start of loom A, and loom measures are taken at each of the six looms. The loom window is the 3.3 s centred on full expansion. BL, body length, the mean length of the three fish in the shoal.

| Measure | Period | Definition | Unit |
|---|---|---|---|
| Swimming speed | Undisturbed period | Mean speed of the three fish | BL/s |
| Activity | Undisturbed period | Fraction of time classed as moving by EthoVision | fraction |
| Burst speed | Undisturbed period | 99th percentile of speed | BL/s |
| Burst acceleration | Undisturbed period | 99th percentile of absolute acceleration | BL/s<sup>2</sup> |
| Nearest-neighbour distance | Undisturbed period | Mean over the three fish of the distance to the nearest other fish | BL |
| Alignment | Undisturbed period | Mean cosine of the angle between the heading of each fish and the heading of the nearest neighbour, over frames when most of the shoal was moving (heading from movement over 0.15 s) | −1 to 1 |
| Convex hull area | Undisturbed period | Area of the triangle formed by the three fish | BL<sup>2</sup> |
| Time near the wall | Undisturbed period | Fraction of time in the outer third of the arena radius | fraction |
| Distance from the centre | Undisturbed period | Mean distance from the arena centre | arena radii |
| Position on the stimulus axis | Undisturbed period | Mean position along the line from the stimulus wall through the centre (negative towards the stimulus wall) | arena radii |
| Startle probability | Each loom | Proportion of the three fish exceeding 10 BL/s from the start of expansion to 5 s after full expansion | 0 to 1 |
| Latency to first startle | Each loom | Time of the first startle relative to full expansion, negative if before, and undefined when no fish startled | s |
| Escape speed | Each loom | 99th percentile of speed in the loom window | BL/s |
| Escape acceleration | Each loom | 99th percentile of absolute acceleration in the loom window | BL/s<sup>2</sup> |
| Nearest-neighbour distance during loom | Each loom | As above, in the loom window | BL |
| Alignment during loom | Each loom | As above, over all frames of the loom window | −1 to 1 |
| Convex hull area during loom | Each loom | As above, in the loom window | BL<sup>2</sup> |
| Position before loom | Each loom | Position on the stimulus axis over the 15 s ending as the disc begins to expand | arena radii |
| Position during loom | Each loom | Position on the stimulus axis in the loom window | arena radii |
| Position after loom | Each loom | Position on the stimulus axis from 1.67 to 5 s after full expansion | arena radii |

A fish was scored as startling if the fish’s speed exceeded 10 BL/s at any time from the start of expansion to 5 s after full expansion, and startle probability is the proportion of the three fish in a shoal that did so. The 10 BL/s threshold was taken from Kuruvilla et al. (2023) when the measures were first computed and was not changed after other thresholds (6, 8, 12, and 15 BL/s) were examined. Away from the looms, a fish exceeded 10 BL/s in 1.3% of 15-s windows, against 29% of loom windows (Figure S1A), so spontaneous bursts could account for roughly 4% of the startles scored at a loom. Startles were also scored in three other ways as checks (Table S1). The first counted only speeds above 10 BL/s within 1.67 s either side of full expansion, the window Kuruvilla et al. (2023) used for the loom, so that startle rates can be compared with theirs. The second required speeds above 10 BL/s on at least 2 consecutive frames, and a variant required 3. The third was a per-fish rule: a fish startled when speed exceeded that fish’s own 99th percentile of undisturbed speed on at least 3 consecutive frames. Position was measured along the line from the stimulus wall through the centre of the arena, in units of arena radius where zero is the centre and negative values lie towards the stimulus wall, so larger values mean the fish sat further from the stimulus. Changes in position are also given in cm, using the mean fitted radius (11.2 cm).

### Microplastic Quantification

After euthanasia (see Ethical Note), fish were rinsed and stored individually. All 237 fish were later dissolved individually for 24 h at room temperature in 10% potassium hydroxide (Essential Depot, Sebring, Florida, USA), at about three times the volume of the fish, in 15 mL tubes (SimPure, Auburn, Washington, USA) in a fume hood. Each solution was filtered through 20 µm filter paper (Whatman 1441-110, Cytiva, Marlborough, Massachusetts, USA), and the filter was examined under a stereo microscope (Cynmar, Yulee, Florida, USA), as described in Schindler et al. (2025). Six fish from two shoals whose sample labels could not be matched with confidence were then set aside, leaving 231. Schindler et al. (2025) counted particles in the other fish of the same tanks, those used in their swimming tests, so the counts reported here come from different fish. Fish were processed in five batches, dissolved on 6, 7, 12, 13, and 14 June 2023 and examined the following day (no dissolution date was recorded for five fish). This procedure recovers particles held on or in the fish, including any on the skin and gills picked up from the holding-tank water that filled the arena, so the counts reported here are microplastics associated with each fish rather than microplastics retained in the gut. Red particles were counted and classified as fibres or fragments, and particles of other colours were recorded separately as background contamination. Particles were counted with the treatment known. While no procedural blanks or spike-recovery tests were run, masks, gloves, and lab coats were worn while processing euthanized fish.

### Statistical Analysis

Since three fish shared an arena, two shoals came from each holding tank, and the microplastic treatment was applied to whole tanks rather than to individual fish, the study design was nested. Fish within a shoal and shoals within a tank are therefore not independent, and the tank is the unit of replication for any treatment comparison. Unless stated otherwise, analyses used linear or generalized linear mixed models with random intercepts for each tank and, where measurements were repeated within a shoal, for each shoal, fitted by maximum likelihood for likelihood ratio tests, the descriptions of change across looms, and the comparisons of loom F from models of all six looms, and by restricted maximum likelihood for the treatment contrasts and other estimates from linear mixed models. Every behavioural model also included three design terms: test day as a random intercept, the order of the tank within the day (first to fourth), and the arena as fixed effects. A term was dropped only where no acceptable fit included that term. Treatment effects were tested with likelihood ratio tests comparing models with and without treatment. Startle counts (the number of the three fish that responded) were modelled as beta-binomial, because a startle can spread from one fish to others (Rosenthal et al., 2015) and a binomial model underestimated the spread of the counts (dispersion test on simulated residuals, *P* = 0.026, against *P* = 0.45 for the beta-binomial). Looms close together in the sequence were more alike than looms far apart, with the correlation of position before the loom falling from 0.38 between neighbouring looms to 0.11 between looms four apart. Since a model treating every pair of looms as equally alike would misstate how precisely two looms can be compared, we let the correlation weaken with the number of looms separating them (a first-order autoregressive structure) for continuous measures taken at every loom. These models were fitted from several starting values, and where none gave an acceptable fit, as for escape acceleration and alignment during the loom in the descriptions of change below, one correlation shared by every pair of looms (compound symmetry) was used instead.

Whether a fish held a given particle type was modelled as binomial, and particle counts as negative binomial, which suits counts in which most values are zero and a few are large, each with processing batch as a fixed effect and random intercepts for tank and shoal, using the batches that held fish of both groups being compared. In four of the five main retention models, the tank and shoal variances were estimated at zero, so the odds ratios equal those of a logistic regression on fish with batch, and the *P* values come from the mixed models. Confidence intervals for these odds ratios are profile-likelihood intervals. Two checks made fewer assumptions: an exact test stratified by batch, and a permutation test that swapped treatment labels between the two tanks compared within each exposure block (the four tanks started on the same day). The exact test used the same fish as the models, whereas the permutation test moved every fish with the tank and so used every batch, not only the batches that held both groups. Since treatments followed the same order of tank numbers in every block, the permutation test treats the two tanks as exchangeable rather than reproducing a random assignment. As a sensitivity check, the models were refitted with the first batch set aside and batch still in the model.

Habituation involves a response declining before levelling off (Rankin et al., 2009), so for each measure taken at every loom (except latency to first startle, which is undefined when no fish startled), and for mean speed in the same windows as the three position measures, we compared five descriptions of change across looms A to E: (1) no change, (2) a steady change, (3) an exponential decline towards a low baseline (hereafter the floor), (4) a decline that stops at loom B, C, or D and stays level afterwards (a breakpoint), and (5) a separate value for each loom. These were compared by Akaike’s information criterion (AIC), counting the rate of the exponential decline and the position of the breakpoint as estimated parameters, and a difference in AIC (ΔAIC) of 2 or more was taken as a distinct difference in support, so a floor was claimed only where the better of the exponential and breakpoint descriptions beat a steady change by at least 2. Loom F was left out of these fits and compared, without correction for multiple testing, with loom E and with loom A, to test whether the response recovered during the longer pause, and with the floor where one was supported. Since loom F followed a longer pause, these comparisons came from a model of all six looms fitted with each candidate correlation structure, including one in which the correlation weakens with the time between looms (an Ornstein-Uhlenbeck structure), and the structure with the lowest AIC was kept. For position, the change from loom E to loom F was also tested on one value per shoal. Whether microplastic treatment changed the response across looms was tested for startle probability, escape speed, and position before the loom, with four likelihood ratio tests for each: treatment by loom in the steady change across looms A to E, treatment by loom across all six looms, treatment by the change from loom E to loom F, and treatment at loom F alone, with the Holm correction across the 12 tests.

To check whether the decline in startling reflected acclimation to the arena, the startle model was refitted with each shoal’s position and swimming speed before each loom as covariates, each split into the shoal’s average and the change within the shoal (Table S1). To check whether changes in shoal position across looms reflected acclimation to the arena, we compared the drift in position over the 10 min of undisturbed recording before loom A, measured in 15-s windows, with the change across looms A to E, fitting one slope for each period in the same model, with slopes that varied among shoals. The change in position from loom E to loom F was then compared with the change that each shoal’s drift before loom A would produce over the same 610 s (a positive difference meaning that the return fell short of the drift), and the slope of position during the pause with the slope before loom A. Whether position and startling recovered by different amounts was tested directly: for each shoal, the changes from loom E to loom F in position and in startle probability were expressed in standard deviations of each measure over all shoals and looms, both signed so that a return towards the value at loom A was negative, and the change in position minus the change in startle probability was tested against zero with Kenward-Roger degrees of freedom (Satterthwaite degrees of freedom as a check). For each fish that startled, recovery time was measured from the startle peak until the fish’s speed, averaged over 1 s, fell to the mean speed of that fish in the 30 s before the loom and stayed there for 5 s, and a fish that had not completed a 5-s return within 60 s was entered as 60 s, a censored time whose true value is at least 55 s. Log recovery times were analysed with loom as a fixed effect and random intercepts for test day, tank, shoal, and fish, which also give the share of variation at each level.

To test whether fish swam differently after a loom, we took each fish’s peak speed from the start of expansion to 5 s after full expansion, and the fish’s mean speed in the 30 s before the disc appeared and from 40 to 100 s after full expansion, at looms A to E. Responses were grouped by peak speed as stationary (below 0.5 BL/s), cruising (0.5 to 6 BL/s), a smaller response (6 to 10 BL/s), or a startle (above 10 BL/s). Peaks above 6 and 10 BL/s occurred in 5.2% and 1.3% of 15-s windows away from the looms. A fish that is slow before a loom tends to be faster afterwards, and the reverse (regression to the mean), so the change in mean speed was modelled with a natural spline of log speed before the loom (four degrees of freedom), loom, the design terms, and random intercepts for tank, shoal, and fish, and each group was compared with the cruising fish. Whether slowing grew with the strength of the response was tested by comparing fish that startled with fish with a smaller response (Kenward-Roger degrees of freedom) and, among fish that responded, by adding log peak speed to the model without the response groups (likelihood ratio test). The same model was fitted to the change from 100 to 160 s after full expansion, before the next disc began to expand. To test whether slowing followed the loom or any fast swimming, the same change was measured in 12 windows per trial of the same lengths and spacing, placed at random in the undisturbed period, and a burst above 6 BL/s was compared with no burst, at the looms and in these windows. Since bursts at the looms were faster, the comparison was repeated with both kinds of burst restricted to peaks of 6 to 10 BL/s. Two further checks fitted the band comparison with separate curves of speed before the burst for looms and random windows, and compared all bursts above 6 BL/s at the looms with those in random windows, with log peak speed as a covariate and each change measured against the change expected without a burst in the same setting. Whether fish that did not startle slowed more when shoal-mates startled was tested by adding the number of shoal-mates that exceeded 10 BL/s at the same loom. For each startle at looms A to E, and for the fastest movement above 2 BL/s of each fish in each 15-s window of the undisturbed period, we measured the net movement along the stimulus axis in the 1 s after the fastest frame. Movements that began in the half of the arena nearest the stimulus and in the far half were compared separately, as the share moving away from the stimulus wall and as a direction index (net movement along the axis divided by the straight-line distance moved, from −1 to 1, which does not grow with speed), using tank means and paired t tests. The models of speed used Satterthwaite degrees of freedom.

Since 20 behavioural measures were examined, *P* values for the treatment comparison were corrected across all 20 with the Holm and the Benjamini and Hochberg procedures. Whether treatment changed the slowing after a loom, a test added after the others and outside the 20 measures, was assessed by adding treatment, and then treatment by response group, to the model of the change in mean speed 40 to 100 s after full expansion (likelihood ratio tests), by comparing each exposed group with the control group (Kenward-Roger degrees of freedom), and by a linear model of the 40 tank means on test day and treatment, with the Holm correction applied across all 21 treatment tests. For each exposed group and each of the 19 continuous measures, the difference from the control group was estimated without adjustment for multiple comparisons, with Kenward-Roger degrees of freedom, from a linear mixed model with the design terms, a random intercept for tank, and, for measures taken at every loom, loom as a fixed effect and a random intercept for shoal (with the autoregressive structure as a check). Each of these 57 differences was expressed in standard deviations among shoals (for measures taken at every loom, the standard deviation of the shoal means over the six looms), and the smallest difference that ten tanks per group could detect with 80% power at α = 0.05 was calculated from the unadjusted standard error of that difference. Since a difference too small to detect is not the same as no difference, each difference was tested for equivalence with two one-sided tests (Lakens, 2017) against bounds of ±0.5 SD, a moderate difference, and counted as equivalent when the unadjusted 90% confidence interval lay inside the bounds. Whether the four treatment groups occupied different regions of behavioural space was tested by permutational multivariate analysis of variance (PERMANOVA) on tank means of the 18 measures defined for every shoal, each scaled to unit variance, which compares the separation between groups with that obtained when group labels are shuffled among the four tanks tested on the same day (9999 permutations). Whether the groups differed in spread was tested in the same way. For this test, two measures were left out: (1) latency to first startle, which is undefined when no fish startled, and (2) alignment before the looms, which is undefined for the one shoal whose fish never moved together. Analyses used R 4.5.3 with lme4 2.0-1, glmmTMB 1.1.14, lmerTest 3.2-1, emmeans 2.0.3, pbkrtest 0.5.5, car 3.1-5, DHARMa 0.5.0, vegan 2.7-5, and permute 0.9-10.

### Ethical Note

All research was conducted in accordance with the Institutional Animal Care and Use Committee of the University of Illinois at Urbana-Champaign (protocol 22095). The 400 fish exposed in the 40 holding tanks were shared between this study and Schindler et al. (2025), and 237 of them were used in the arena trials reported here. Only 400 of the 1000 fish obtained were exposed, because 40 holding tanks were available, ten per treatment, with ten fish in each tank. The fish were juveniles from a commercial hatchery (Welpman Springs Hatchery, Stover, Missouri, USA), and sex was not determined. Tanks were checked and fish fed once a day throughout the 15 days of exposure, and deceased fish were recorded and removed. No enrichment was added to the tanks. Across both studies, 32 of the 400 fish died before the behavioural trials, with no difference in mortality among treatments (Schindler et al., 2025). Since the purpose of the study was to measure the effects of microplastic exposure, exposing the fish was unavoidable, and the exposure was shared with Schindler et al. (2025), whose swimming tests used other fish from the same tanks. The looming stimulus was an image on a tablet screen at the arena wall, shown six times during a trial of about 35 min. At the end of each trial, fish were euthanized by immersion in MS-222 at more than 500 mg/L (Ayala-Soldado et al., 2023; Schindler et al., 2025; von Krogh et al., 2021). Euthanasia was needed to count the microplastics in each fish.

## Results

### Response to Each Loom

All looms produced a brief, pronounced increase in swimming speed (Figure 2). Speed did not change while the disc was expanding and rose sharply as the disc reached full size. At 272 of 468 loom presentations where at least one fish startled, the first startle came a median of 0.15 s before the logged full expansion (interquartile range 0.22 to 0.10 s before). Over the 3 s from 0.45 s before to 2.55 s after full expansion, mean speed rose from 0.24 BL/s, the mean over the 30 s before the disc appeared, to 1.09 BL/s, an increase of 0.84 BL/s (95% confidence interval 0.75 to 0.94, *P* < 0.001), and speed rose at each of the six looms taken separately (paired t tests over the 78 shoals, increases of 0.73 to 0.96 BL/s, *t*_77_ = 9.13 to 11.43, each *P* < 0.001). The average trace peaks higher, at 1.84 BL/s, because the trace shows the average at single time points rather than a 3-s mean (Figure 2B). Speed then fell steadily ( *P* < 0.001) and was back at the pre-loom level by 40 s after the disc first appeared ( *P* = 0.38). Fish that startled took a median of 15 s to slow to their pre-loom speed (interquartile range 7 to 36 s), and then swam more slowly than before. Fish in the same shoal recovered on similar timescales: 26% of the variation in recovery time lay between shoals, 7% between test days, and only 1% between fish within a shoal, with most of the remainder between looms for the same fish (69 of the 407 recovery times were censored, 5 of them because the recording ended). Recovery time did not change detectably across looms (χ²_5_ = 6.45, *P* = 0.26).

**Figure 2.**
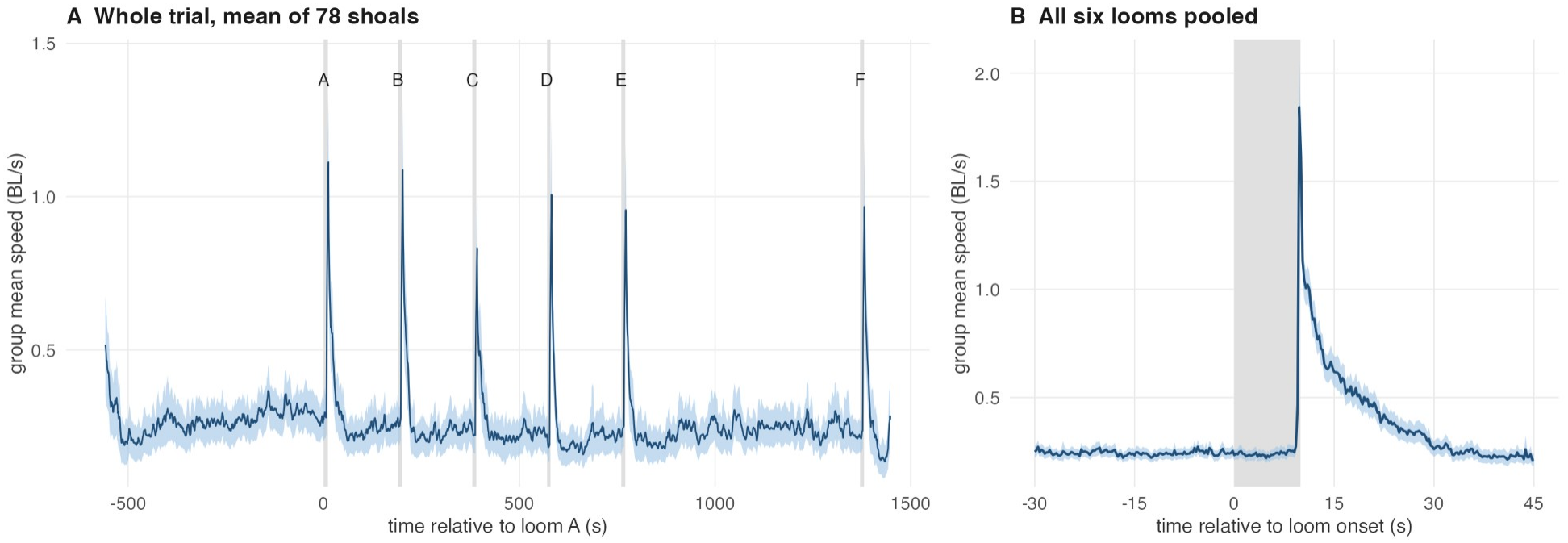
Escape response to the looming stimulus, as group mean speed in body lengths per second (BL/s). (A) The whole trial as a 5-s running mean, averaged over 78 shoals and aligned on loom A, with 95% confidence shading and grey bars marking the six looms. A separate response is visible at each loom, including loom F after the 10-min pause. Fewer shoals contribute after loom F (33 at the right edge of the panel), because some recordings ended soon after the last loom. (B) The six looms of every shoal pooled into one average, with 95% confidence shading and the expansion of the disc in grey. The average includes 446 of the 468 loom traces, because 22 recordings ended less than 50 s after loom F began.

### Escape Suppression Across Looms

Across looms A to E, startle probability declined from 0.36 at loom A (85 of 234 fish) to 0.27 at loom E (64 of 234 fish), an odds ratio of 0.90 per loom (95% confidence interval 0.82 to 0.995, χ² _1_ = 4.22, *P* = 0.040; Figure 3B). The shape of the decline was not resolved, so no floor, or low baseline, is claimed since a steady decline and a decline that levels off described the change almost equally well (ΔAIC = 0.4, below the difference of 2 taken as distinct support), and both described the change better than no change (ΔAIC = 2.2 and 2.6; Table S2). The decline went in the same direction at every startle threshold from 6 to 15 BL/s (odds ratio per loom 0.90 to 0.95) but reached *P* < 0.05 only at the 10 BL/s threshold used here (*P* = 0.040, against *P* = 0.069 to 0.35 at the other thresholds; Figure S1B, Table S3).

**Figure 3.**
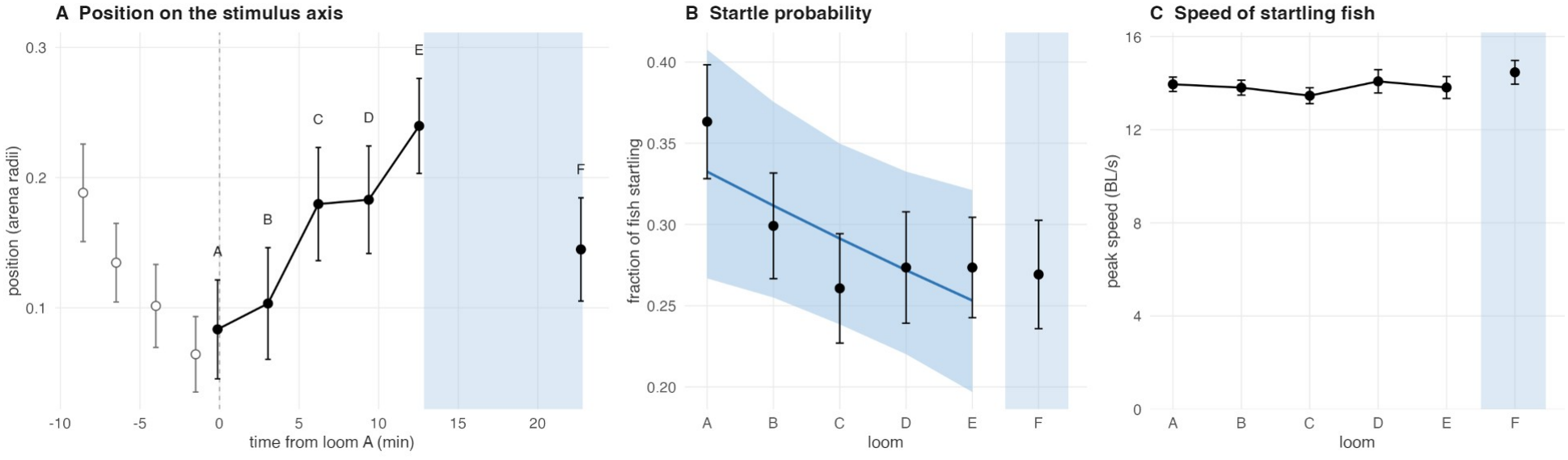
Behavioural change across the six looms, with the 10-min pause shaded in A, and loom F, after the pause, shaded in B and C. (A) Position on the stimulus axis, in arena radii (one radius of the tracked area is 11.2 cm), against time from loom A. Open circles show the undisturbed period before loom A in bins of 150 s (the earliest bin, 165 s), and filled circles the 15 s before each loom. Positive values are away from the stimulus wall. (B) Startle probability, the proportion of the three fish in a shoal exceeding 10 BL/s during expansion and the 5 s after. The blue line is the steady decline fitted to looms A to E, averaged over shoals, with a 95% confidence band. (C) Peak speed, in BL/s, of the fish that startled (61 to 85 fish per loom), which did not change detectably across looms. Points are means with standard errors.

The decline was similar in size, though less certain, when the pre-loom position and speed of each shoal were added as covariates (odds ratio 0.92, 95% confidence interval 0.83 to 1.01, *P* = 0.089), and within-shoal changes in position and speed did not predict startling. Both covariates are themselves partly responses to the looms, so this check removes part of the effect being tested. The decline was also similar when startles were scored in the window used by Kuruvilla et al. (2023), 1.67 s either side of full expansion (odds ratio 0.90, *P* = 0.028), when the 38 startles that depended on a doubtful tracking frame were removed (0.91, *P* = 0.054), and under a per-fish rule that scored a startle when a fish exceeded the 99th percentile of the fish’s own undisturbed speed on 3 consecutive frames (0.89, *P* = 0.051; Table S1). The per-fish threshold had a median of 2.1 BL/s, and the per-fish rule scored a startle in about 13% of 15-s windows away from the looms, against 1.3% for the 10 BL/s threshold. Requiring 2 consecutive frames above 10 BL/s kept 127 of the 407 startles and gave a steeper decline (odds ratio 0.79, *P* = 0.002). Requiring 3 consecutive frames kept only 17, so that rule cannot be used at 20 frames per second, at which most startles never exceeded 10 BL/s on two consecutive frames (280 of 407).

Fish that startled reached a similar peak speed at every loom, 13.95 BL/s at loom A and 13.81 BL/s at loom E (change per loom −0.005 BL/s, 95% confidence interval −0.24 to 0.23, *P* = 0.97; Figure 3C). Escape speed, set by the fastest frames of each shoal during the loom, fell over the same looms by 0.37 BL/s per loom (95% confidence interval 0.12 to 0.62, χ²_1_ = 7.89, *P* = 0.005), a decline driven by how many fish startled: escape speed across all six looms averaged 2.8 BL/s when no fish in the shoal startled and 13.1 BL/s when all three did. Escape speed was the only measure with a supported floor, at loom C (ΔAIC = 2.7 against a steady decline; Table S2). When two or more fish in a shoal startled at the same loom, their peaks were close in time. Of the 135 gaps between the first fish and each later fish, 38% were within the same frame, 62% within one frame (0.05 s), and 31% were three or more frames long. At 20 frames per second, however, simultaneous and successive startles cannot be told apart. Of the other measures taken at each loom, escape acceleration, nearest-neighbour distance, convex hull area, and alignment were described as well by no change as by any decline (Table S2). Mean speed at each loom, which is not among the 20 measures of Table 1, fell slightly during and after the loom (no change fitted worse than the best description, by ΔAIC = 2.1 and 2.3) and in the 15 s before each loom (by 0.013 BL/s per loom, 95% confidence interval 0.001 to 0.025, χ²_1_ = 4.42, *P* = 0.036).

### Spatial Avoidance Across Looms

Over the same looms the shoals moved away from the stimulus wall, by 0.039 arena radii (0.44 cm) per loom (95% confidence interval 0.014 to 0.064, χ²_1_ = 9.09, *P* = 0.003; Figure 3A), with no sign of levelling off (Table S2). Over looms A to E this amounts to about 1.8 cm, or a third of a body length. Position in the 1.67 to 5 s after full expansion shifted the same way (0.026 arena radii per loom, χ²_1_ = 6.19, *P* = 0.013), whereas position during the loom did not change detectably (χ²_1_ = 3.02, *P* = 0.082; ΔAIC values in Table S2). During the 10 min of undisturbed recording before loom A, position drifted the other way, towards the stimulus wall, by 0.046 arena radii (0.52 cm) per 190 s (95% confidence interval 0.016 to 0.077, *P* = 0.003), and the looms reversed this drift (difference in slope *P* < 0.001; Figure 3A).

### Recovery After the Pause

After the 10-min pause, startle probability stayed at the level of loom E, whereas position tended to move back towards the value at loom A. Startle probability at loom F did not differ from loom E (odds ratio 0.96, 95% confidence interval 0.61 to 1.50, *P* = 0.86) and stayed below loom A (odds ratio 0.63, 95% confidence interval 0.40 to 0.97, *P* = 0.034; Figure 3B). At the other thresholds, loom F did not differ from loom A (*P* = 0.21 to 0.70; Table S3), and under the other startle rules and without the startles that depended on a doubtful tracking frame, the comparison of loom F with loom A gave *P* = 0.021 to 0.051 (Table S1). At loom F the shoals sat 0.095 arena radii (1.1 cm) closer to the stimulus wall than at loom E, a tendency whose *P* value depended on the model (*P* = 0.034 under the first-order autoregressive structure kept in Table S2, 0.058 under the Ornstein-Uhlenbeck structure, and 0.076 when the change was tested on one value per shoal), and their position did not differ detectably from loom A (0.06 arena radii farther from the wall, 95% confidence interval −0.04 to 0.17, *P* = 0.25). The mean position at loom F lay between the value at loom A and the values at looms C and D (Figure 3A). This return was no larger than the 0.15 arena radii (1.7 cm) that the drift towards the stimulus wall before loom A would produce over the same 610 s (the return fell 0.06 arena radii short of that drift, 95% confidence interval −0.12 to 0.23, *P* = 0.48), and the slope of position during the pause did not differ from the slope before loom A ( *P* = 0.58). A direct comparison of the change from loom E to loom F, with both measures in standard deviations over all shoals and looms, did not detect a difference between startle probability and position (position minus startle probability, −0.28 standard deviations, 95% confidence interval −0.70 to 0.14, *P* = 0.17, or *P* = 0.13 with Satterthwaite degrees of freedom).

### Swimming After a Loom

Fish that responded to a loom swam more slowly afterwards, and the harder they responded, the more they slowed (Figure 4A, B). Among fish that responded, the slowing grew with peak speed, by 0.096 BL/s for each tenfold increase (95% confidence interval 0.011 to 0.182, χ²_1_ = 5.03, *P* = 0.025), although fish that startled did not slow significantly more than fish with a smaller response (0.019 BL/s more, −0.002 to 0.041, *P* = 0.078). Compared with fish that cruised at the same loom from the same starting speed, fish that startled swam 0.064 BL/s slower 40 to 100 s after full expansion (95% confidence interval 0.043 to 0.084, *P* < 0.001), and fish with a smaller response 0.044 BL/s slower (0.023 to 0.065, *P* < 0.001). On average, fish that startled went from 0.28 BL/s before the loom to 0.20 BL/s afterwards, and they were still 0.026 BL/s slower than cruising fish 100 to 160 s after full expansion (0.002 to 0.051, *P* = 0.035). Fish also slowed after spontaneous bursts above 6 BL/s in the undisturbed period, by 0.034 BL/s against windows without a burst (0.007 to 0.061, *P* = 0.012), although bursts at the looms were faster. Among bursts of 6 to 10 BL/s, which reached similar peak speeds with and without a loom (means 8.0 and 7.7 BL/s), fish slowed by 0.047 BL/s after a burst at a loom (0.025 to 0.069) and by 0.025 BL/s after a spontaneous burst (−0.005 to 0.056; Figure 4C). Whether these differed depended on the model ( *P* = 0.25 with one curve for speed before the burst, 0.036 with separate curves for looms and random windows, and 0.42 across all bursts above 6 BL/s with peak speed as a covariate). Fish that did not startle slowed when their shoal-mates did, by 0.031 BL/s for each shoal-mate that startled (0.016 to 0.046, *P* < 0.001; Figure S2). Escapes also carried fish away from the stimulus, and of the startles that began in the half of the arena nearest the stimulus, 82% moved away from the stimulus wall in the next second (152 startles), against 68% of fast movements above 2 BL/s in the undisturbed period (1162). On tank means, startles moved away more often (by 0.14, 0.04 to 0.23, *P* = 0.005), more directly (direction index 0.47 against 0.25, *P* < 0.001), and farther (4.9 against 1.9 cm). In the far half, near the opposite wall, startles moved away no more often than fast movements in the undisturbed period ( *P* = 0.13), although slightly more directly (direction index higher by 0.14, *P* = 0.041).

**Figure 4.**
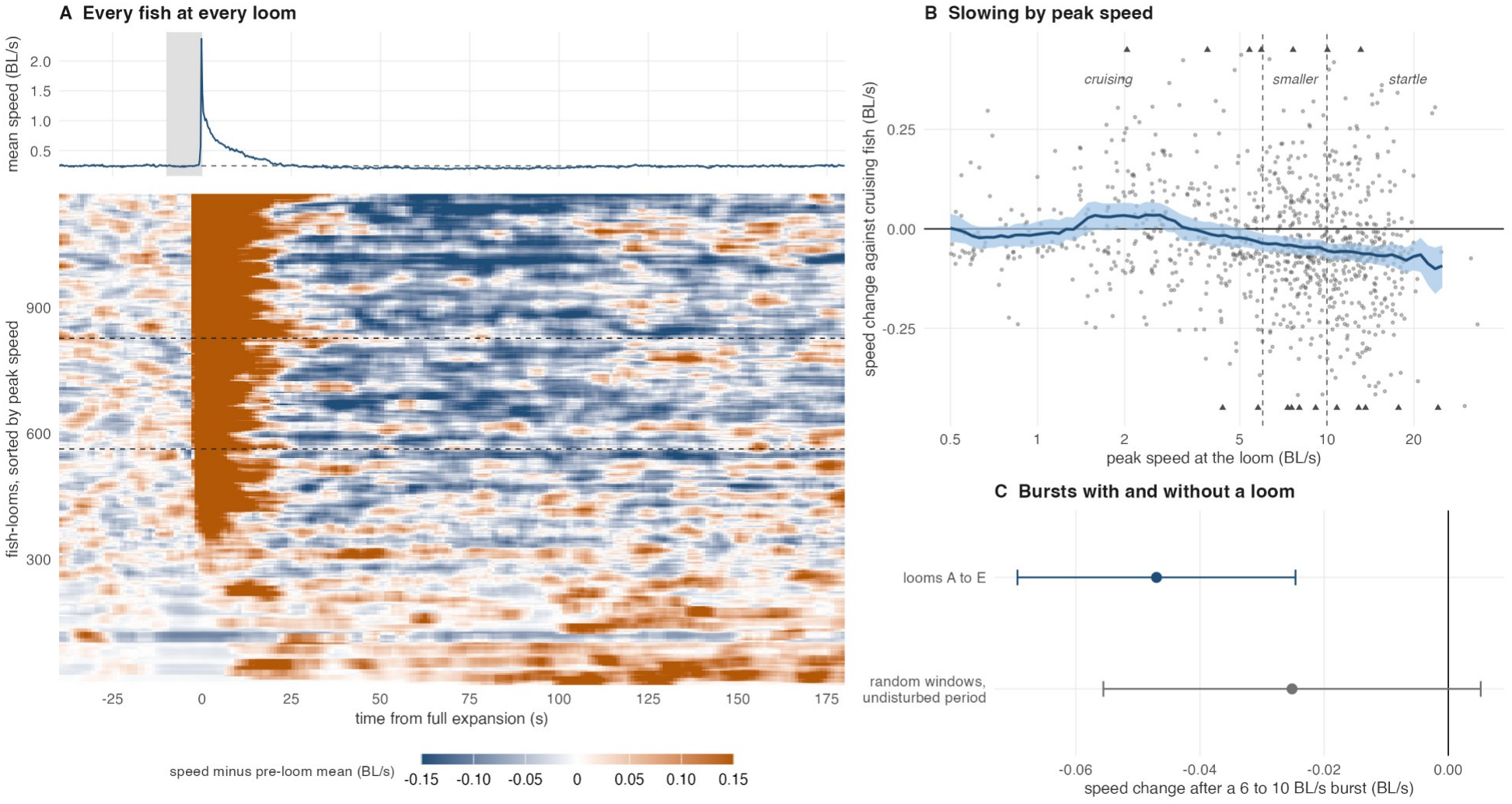
Swimming after a loom. (A) Each row is one fish at one loom (looms A to E, 1170 fish-looms), sorted by the fish’s peak speed from the start of expansion to 5 s after full expansion. Colour is the fish’s speed minus the fish’s own mean speed in the 30 s before the disc appeared, smoothed over 5 s and 25 rows and capped at ±0.15 BL/s. Dashed lines mark peak speeds of 6 and 10 BL/s, exceeded at 52% and 29% of fish-looms, against 5.2% and 1.3% of 15-s windows away from the looms (Table S3). The upper strip is the mean speed of all fish, with the expansion of the disc in grey and the mean speed before the loom dashed. (B) Change in mean speed from the 30 s before the loom to 40 to 100 s after full expansion, against the change expected for a fish that cruised (0.5 to 6 BL/s) at the same loom from the same starting speed, by peak speed on a logarithmic axis, with dashed lines at 6 and 10 BL/s. Points are fish-looms (18 beyond the axis limits are drawn as triangles at the edge), and the line is a running mean with a 95% band from resampling tanks. Stationary fish (below 0.5 BL/s, 184 fish-looms) are left out. (C) The difference in this change between a burst of 6 to 10 BL/s and no burst, estimated by the model, at looms A to E (264 bursts) and in random windows of the undisturbed period (106 bursts), with 95% confidence intervals.

### Microplastic Counts in the Fish

The number of red particles associated with each fish varied widely (Figure 5). Most fish held no red particles at all (70% of 231), and three individuals accounted for almost 40% of all red particles recovered (94 of 242). All three were processed in the first of the five batches. The first batch held 47 of the 231 fish but 124 of the 170 red fragments recovered, including 57 of the 58 found in control fish (Figure 5A, Table S4). The excess was specific to red fragments. Among fish given no fragments, 8 of 24 in the first batch held red fragments against 2 of 90 in later batches (odds ratio 22, *P* < 0.001), whereas red fibres in fish never given fibres (*P* = 0.75) and particles of other colours in all fish (*P* = 0.16) were no more common in the first batch. The red fragments in control fish therefore most likely entered during processing of that batch, as contamination from treatment material in the laboratory, and not during exposure. Particles of other colours were found in about half of the fish in every treatment group and did not differ among treatments (*P* = 0.56), so background contamination from outside the experiment was similar across treatments.

**Figure 5.**
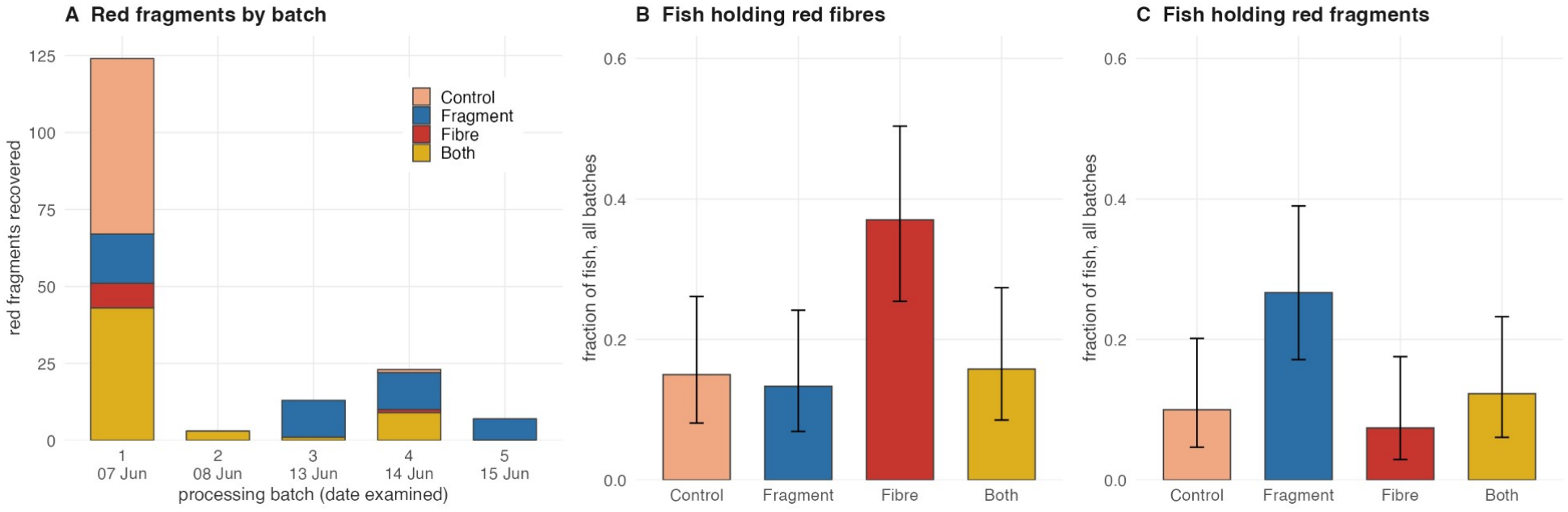
Microplastics associated with each fish after 15 days of exposure, counted in whole dissolved fish. (A) Red fragments recovered in each of the five processing batches, coloured by treatment. The first batch held most of the fragments, including nearly all of those in control fish. (B) Proportion of fish holding at least one red fibre and (C) at least one red fragment, by treatment, over all five batches. Error bars are Wilson 95% confidence intervals.

With processing batch in the model, fish given fibres held fibres more often than controls (15 of 39 against 9 of 60 fish in the batches that held both groups; odds ratio 3.6, 95% confidence interval 1.4 to 10.0, *P* = 0.012; Table S5), and the difference held in a test stratified by batch (*P* = 0.015) and in a permutation test over all five batches that exchanged treatment labels between tanks that began exposure on the same day (20 of 54 against 9 of 60 fish, *P* = 0.010; Figure 5B). Fish given fragments held fragments more often than controls, but the evidence was weaker (13 of 42 against 6 of 41 fish; odds ratio 3.1, 95% confidence interval 0.99 to 10.8, *P* = 0.052; exact test *P* = 0.097), and the permutation test gave *P* = 0.063 (16 of 60 against 6 of 60 fish; Figure 5C). With the first batch set aside and batch still in the model, the fibre difference was similar (odds ratio 3.9, 95% confidence interval 1.2 to 13.9, *P* = 0.024), and the fragment difference was larger but rested on few fish (7 of 30 against 1 of 29; odds ratio 8.6, 95% confidence interval 1.4 to 167, *P* = 0.027, exact test *P* = 0.054), so the two fragment estimates bracket the effect. Fish given both particle types did not differ from controls in either type (fibres *P* = 0.68, fragments *P* = 0.62). Red fibres were also found in 17 of the 120 fish never given fibres (14%), in every batch, against 20 of the 54 fish in the fibre group (37%) and 9 of the 57 fish given both types (16%). No procedural blanks were run, so the source of these background fibres is unknown.

### Microplastic Treatment and Behaviour

No behavioural measure differed among microplastic treatments. None of the 20 measures was significant under either correction for multiple testing (smallest uncorrected *P* for burst speed, χ²_3_ = 10.27, *P* = 0.016, 0.33 after either correction; Table S6). The four treatment groups also did not occupy different regions of behavioural space: treatment accounted for 5.7% of variation (*P* = 0.76, with treatment labels permuted among the tanks tested on the same day), and the spread of points within groups was similar across groups (*P* = 0.59), so the result does not reflect unequal variability (Figure 6B). None of the 57 comparisons against the control group (19 continuous measures in each of three exposed groups) was significant, and none was equivalent within ±0.5 standard deviations among shoals (the 90% intervals were themselves about ±0.6 standard deviations wide, so equivalence could not have been shown with ten tanks per group). Every comparison ruled out differences larger than 1.1 standard deviations, and half ruled out differences larger than about 0.7 (90% confidence intervals; Figure 6A). With ten tanks per group and 80% power, the smallest detectable difference was a median of 1.0 standard deviation (range 0.9 to 1.1). One further test asked whether treatment changed the slowing after a loom, and adding treatment to the model of that change gave χ²_3_ = 10.76, *P* = 0.013 (0.27 after Holm correction across 21 tests). No exposed group differed from the control group (smallest *P* = 0.080, fragments), treatment by response group gave χ²_9_ = 8.21, *P* = 0.51, and a test of treatment on the 40 tank means gave *F*_3,27_ = 3.30, *P* = 0.035.

**Figure 6.**
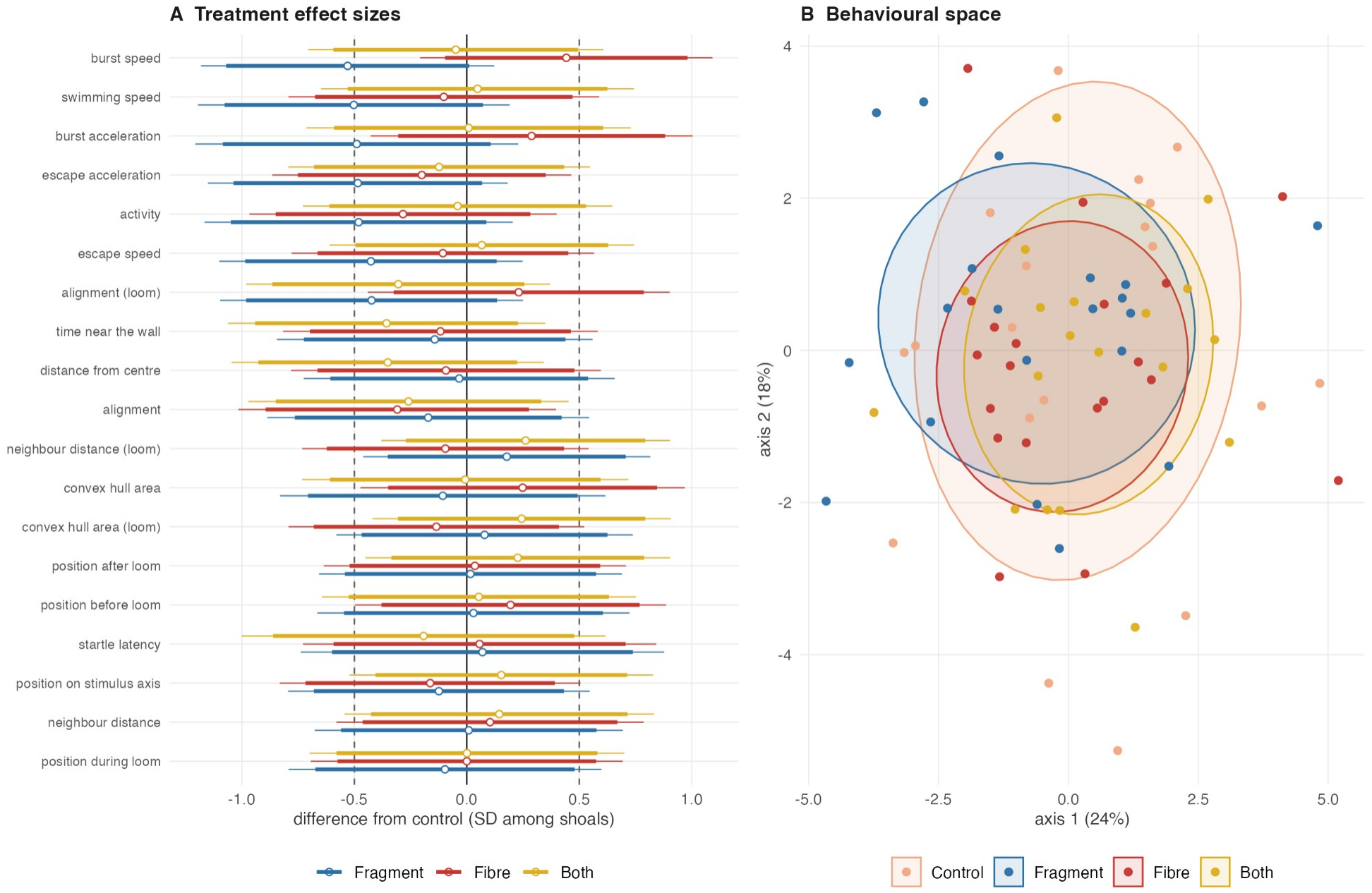
No detectable effect of microplastic treatment. (A) Difference between each exposed group and the control group for the 19 continuous behavioural measures, in standard deviations among shoals (for measures taken at every loom, the standard deviation of the shoal means over the six looms). Rows are sorted by the largest of the three differences in absolute value, with the largest at the top. Points are estimated differences, thick lines unadjusted 90% confidence intervals, and thin lines unadjusted 95% confidence intervals. Dashed lines mark equivalence bounds of ±0.5 standard deviations. A filled point would mark a difference whose 90% interval lies inside the bounds, and no point is filled. Every 95% interval includes zero. Startle probability, the 20th measure, is a proportion and was tested separately (*P* = 0.81). (B) Principal component analysis of the 18 measures defined for every shoal, one point per shoal (78 shoals, whereas the test of treatment used 40 tank means), in which shoals that behaved similarly sit close together. Latency and alignment before the looms are left out. Ellipses enclose 68% of each treatment group and overlap largely.

Treatment did not detectably change the decline across looms A to E (treatment by loom χ² _3_ = 0.62, *P* = 0.89 for startle probability, χ²_3_ = 1.60, *P* = 0.66 for escape speed, and χ²_3_ = 1.85, *P* = 0.60 for position before the loom), although the confidence intervals on these differences include differences as large as the decline (Table S7). No test of treatment at loom F alone, or of treatment by the change from loom E to loom F, reached *P* < 0.05. Of these tests, the lowest *P* value was for startle probability at loom F alone (χ²_3_ = 7.73, *P* = 0.052, or 0.62 after Holm correction across the 12 tests). Adding test day, order within the day, and arena to the models did not change the outcome of any of the 20 treatment tests. Arena differed for six of the 20 measures, most clearly in spacing (nearest-neighbour distance 0.15 BL larger in arena 2, *P* = 0.001), which may reflect camera calibration rather than behaviour.

## Discussion

Most of what is known about how fish respond to a repeated looming threat comes from larval zebrafish and other fish tested alone or restrained, so whether escape weakens in the same way in freely swimming groups, and whether other parts of anti-predator behaviour change along with escape, has remained open. Kuruvilla et al. (2023) found that fewer golden shiners startled across five looms, alone and in groups. Here we check a pause to test whether startling recovers, and follow where the shoals sit and how fast they swim between looms. In shoals of golden shiners, three parts of anti-predator behaviour changed across the repeated looms: (1) fewer fish startled (escape suppression), (2) the shoals moved away from the stimulus wall (spatial avoidance), and (3) fish that responded were still swimming more slowly about a minute later, and 100 to 160 s later for fish that startled. Since startling declined while avoidance built up, measuring escape alone would have understated how much behaviour changed as the threat repeated. Additionally, 15 days of exposure to microplastics did not detectably alter escape suppression or spatial avoidance, and the slowing after a loom differed among treatments only before correction for multiple testing, with no exposed group differing from the control group.

Escape suppression in these shoals resembled the decline described in solitary and restrained fish, but was modest. Startling declined across five looms 3 min apart, as in larval zebrafish (Fotowat and Engert, 2023) and in shoaling minnows shown a model predator repeatedly (Magurran and Girling, 1986), yet the decline was statistically significant only at the 10 BL/s threshold. Since the escapes that did occur stayed as fast as at the first loom, the decline more likely reflects how readily an escape was triggered than motor fatigue. Whether the decline is habituation remains open, since the design tested only two of the ten characteristics listed by Rankin et al. (2009), namely a decline with repetition and recovery when the stimulus is withheld, the decline could not be shown to level off, and recovery after the 10-min pause could not be shown (the interval for loom F against loom E, 0.61 to 1.50, runs from a further decline to nearly full recovery). Habituation of the acoustic startle in larval zebrafish lasts from minutes to at least 18 h depending on how stimuli are delivered (Roberts et al., 2016), so recovery may need a much longer pause, and sensory adaptation cannot be excluded. Studies of repeated threats in groups should test more of these characteristics, such as stimulus specificity and dishabituation, before calling a decline in escape habituation. A stimulus that darkens without expanding would show whether expansion or darkening triggers the escape, since speed rose only as the disc reached full size, when the screen was also darkest.

While escapes became less likely, avoidance built up across the looms and fish swam more slowly after responding. Avoiding places where a predator has appeared and reducing activity are widespread responses to predation risk (Werner et al., 1983; Lima and Dill, 1990), and both cost time that could be spent feeding (Lima and Bednekoff, 1999). Whether the slowing is a response to the threat or an after-effect of fast swimming could not be settled, since fish also slowed after spontaneous bursts. Fish that did not startle, however, slowed in step with the number of shoal-mates that startled. That slowing was likely not an after-effect of their own fast swimming, and is instead consistent with information about the threat spreading through the shoal, as startles spread through golden shiner schools (Rosenthal et al., 2015; Sosna et al., 2019), although all three fish saw the same loom. In the wild, these changes could let a shoal save the cost of repeated escapes from a threat that proves harmless while keeping away from where the threat appeared, at a cost in time spent foraging (Lima and Bednekoff, 1999; Blumstein, 2016). In a future study, varying group size would better show whether this balance holds in the larger shoals that golden shiners form in the wild.

Recovery after the pause did not separate the components, and neither did the direct comparison. Position tended to move back towards loom A while startling stayed at the level of loom E, which would suggest that the two are governed separately. The return was, however, no larger than the pre-loom drift towards the stimulus wall would produce over the same time, so the return may be the drift resuming once the looms stopped. If the two do recover at different rates, position may track an ongoing assessment of where risk lies, as threat-sensitive avoidance in damselfish is scaled to the level of risk (Helfman, 1989), while startling depends on a dedicated visual escape pathway (Temizer et al., 2015), whose response weakens with repetition (Fotowat and Engert, 2023). Trials without looms and pauses of several lengths would then separate drift from recovery and show how long each change takes to reverse. Trials without looms would also show how much of the decline in startling reflects the looms and how much reflects time in the arena.

Fifteen days of exposure to microplastics had no detectable effect on the 20 behavioural measures, the slowing after a loom differed among treatments only before correction for multiple testing, and the null result carries most weight for fibres, the particle type with the most evidence of reaching the fish. The result agrees with Schindler et al. (2025) and with studies reporting no effect on behaviour, condition, or reproduction in other fishes (Tosetto et al., 2017; Critchell and Hoogenboom, 2018; Bour et al., 2022; McCormick et al., 2023), but contrasts with reports of altered swimming at more controlled doses (Chen et al., 2020), of altered behaviour and metabolism in fish fed polystyrene nanoplastics through a food chain (Mattsson et al., 2015), and of altered behaviour and survival in the field (McCormick et al., 2020). Counts of particles in the fish did not agree between the two studies, however. In other fish from the same tanks, Schindler et al. (2025) found more particles in the group given both particle types and no difference from controls in the fibre or fragment groups, whereas here the fibre group held fibres more often than controls and the group given both types did not. For fragments the evidence of exposure was weaker, perhaps because fragments passed through the gut in the roughly 24 h between the last dose and euthanasia (Roch et al., 2021; for fibres, Hou et al., 2023), were not taken in (Roch et al., 2020) or expelled (Xiong et al., 2019), were retained less readily than elongate fibres (Xiong et al., 2019), were lost during processing, or settled to the tank bottom, where siphoning may have removed them. For fragments, then, the result may say more about uptake and retention than about effects, although irregular particles can erode or block the gut even when they pass through quickly (Jovanović, 2017).

The study can exclude large effects of short-term exposure but not small ones. With ten tanks per group, differences smaller than about one standard deviation could not be detected, and detecting differences half that size would need about four times as many tanks. The tracked area was also only about four body lengths across, so measures of spacing describe behaviour in a confined space and not true schooling. In future work, two practices could make studies on microplastics more informative: (1) reporting exposure by particle type, rather than as one total, revealed how unevenly the treatments reached the fish, and (2) checking counts by processing batch revealed contamination of one batch with red fragments, including nearly all of those found in control fish. Effect studies rarely verify background contamination and often do not verify exposure concentrations (de Ruijter et al., 2020), so studies reporting no effect of microplastics should confirm and report uptake for each particle type, with procedural blanks for each processing batch (Hermsen et al., 2018), before drawing a conclusion. Behaviour is also seldom considered in regulatory ecotoxicology, largely for lack of standardized methods (Ford et al., 2021), and an assay that records escape, position, and activity after a verified dose at different developmental stages would test whether a retained dose alters any part of the response to a predator.

## Author contributions

**Preston C. Pennington**: Conceptualization, Methodology, Investigation, Formal analysis, Data curation, Visualization, Writing - original draft, Writing - review & editing. **Melissa C. Schindler**: Investigation, Data curation, Writing - review & editing. **David A. Hernandez**: Data curation, Writing - review & editing. **Michael J. Louison**: Conceptualization, Methodology, Investigation, Supervision, Writing - review & editing. **Anthony I. Dell**: Conceptualization, Methodology, Investigation, Formal analysis, Supervision, Funding acquisition, Writing - review & editing.

## Declaration of interest

The authors declare no conflicts of interest.

## Acknowledgments

We thank the National Great Rivers Research and Education Center (East Alton, Illinois, USA) for helping to facilitate this project, Welpman Springs Hatchery for providing the experimental golden shiners, and John Connock for video tracking assistance. This work was supported by the U.S. National Science Foundation Macrosystems Biology Award DEB-2017740 to AID. The exposure experiment was funded by the National Great Rivers Research and Education Center and the Illinois Environmental Protection Agency. The funders had no role in the study design; in the collection, analysis, or interpretation of the data; in writing the manuscript; or in the decision to submit the manuscript for publication.

## Declaration of generative AI and AI-assisted technologies in the manuscript preparation process

During the preparation of this work the authors used Claude (Anthropic) to write and check the R analysis code, draft and edit text, check references, and assemble the shared files. After using this tool, the authors reviewed and revised as needed and take full responsibility for the content of the article.

## Notes

### Competing Interest Statement

The authors have declared no competing interest.

## References

Ayala-Soldado, N., Mora-Medina, R., Lora-Benítez, A.J., Gonçalves Reis, L.P., Molina-López, A.M., Moyano-Salvago, M.R., 2023. Comparative study of tricaine methanesulfonate (MS-222) and eugenol as euthanasia agents in zebrafish (Danio rerio) as an experimental model. Laboratory Animals 57, 236–246. 10.1177/00236772221143939

Blumstein, D.T., 2016. Habituation and sensitization: new thoughts about old ideas. Animal Behaviour 120, 255–262. 10.1016/j.anbehav.2016.05.012

Bour, A., Leoni, D., Sundh, H., Carney Almroth, B., 2022. Exposure to textile microfibers causes no effect on blood, behavior and tissue morphology in the three-spined stickleback (Gasterosteus aculeatus). Marine Pollution Bulletin 180, 113755. 10.1016/j.marpolbul.2022.113755

Cannon, M.F., Pennington, P.C., Montaño, I., Schindler, M.C., Dell, A.I., Louison, M.J., 2025. Foraging response of bluegill Lepomis macrochirus to microplastics and subsequent impacts on swimming performance. Animal Behaviour 221, 123079. 10.1016/j.anbehav.2025.123079

Carey, N., 2019. nicholascarey/loomeR: Looping, custom frame numbers and filenames! Version 0.3.0. Zenodo. 10.5281/zenodo.3279092

Chen, Q., Lackmann, C., Wang, W., Seiler, T.-B., Hollert, H., Shi, H., 2020. Microplastics Lead to Hyperactive Swimming Behaviour in Adult Zebrafish. Aquatic Toxicology 224, 105521. 10.1016/j.aquatox.2020.105521

Critchell, K., Hoogenboom, M.O., 2018. Effects of microplastic exposure on the body condition and behaviour of planktivorous reef fish (Acanthochromis polyacanthus). PLoS ONE 13, e0193308. 10.1371/journal.pone.0193308

de Ruijter, V.N., Redondo-Hasselerharm, P.E., Gouin, T., Koelmans, A.A., 2020. Quality criteria for microplastic effect studies in the context of risk assessment: a critical review. Environmental Science & Technology 54, 11692–11705. 10.1021/acs.est.0c03057

Dill, L.M., 1974a. The escape response of the zebra danio (Brachydanio rerio) I. The stimulus for escape. Animal Behaviour 22, 711–722. 10.1016/s0003-3472(74)80022-9

Dill, L.M., 1974b. The escape response of the zebra danio (Brachydanio rerio) II. The effect of experience. Animal Behaviour 22, 723–730. 10.1016/s0003-3472(74)80023-0

Domenici, P., 2010. Context-dependent variability in the components of fish escape response: integrating locomotor performance and behavior. Journal of Experimental Zoology Part A: Ecological Genetics and Physiology 313A, 59–79. 10.1002/jez.580

Domenici, P., Blake, R.W., 1997. The Kinematics and Performance of Fish Fast-Start Swimming. Journal of Experimental Biology 200, 1165–1178. 10.1242/jeb.200.8.1165

Ford, A.T., Ågerstrand, M., Brooks, B.W., Allen, J., Bertram, M.G., Brodin, T., Dang, Z., Duquesne, S., Sahm, R., Hoffmann, F., Hollert, H., Jacob, S., Klüver, N., Lazorchak, J.M., Ledesma, M., Melvin, S.D., Mohr, S., Padilla, S., Pyle, G.G., Scholz, S., Saaristo, M., Smit, E., Steevens, J.A., van den Berg, S., Kloas, W., Wong, B.B.M., Ziegler, M., Maack, G., 2021. The role of behavioral ecotoxicology in environmental protection. Environmental Science & Technology 55, 5620–5628. 10.1021/acs.est.0c06493

Fotowat, H., Engert, F., 2023. Neural circuits underlying habituation of visually evoked escape behaviors in larval zebrafish. eLife 12, e82916. 10.7554/elife.82916

Hein, A.M., Gil, M.A., Twomey, C.R., Couzin, I.D., Levin, S.A., 2018. Conserved behavioral circuits govern high-speed decision-making in wild fish shoals. Proceedings of the National Academy of Sciences 115, 12224–12228. 10.1073/pnas.1809140115

Helfman, G.S., 1989. Threat-sensitive predator avoidance in damselfish-trumpetfish interactions. Behavioral Ecology and Sociobiology 24, 47–58. 10.1007/bf00300117

Herbert-Read, J.E., Buhl, J., Hu, F., Ward, A.J.W., Sumpter, D.J.T., 2015. Initiation and spread of escape waves within animal groups. Royal Society Open Science 2, 140355. 10.1098/rsos.140355

Hermsen, E., Mintenig, S.M., Besseling, E., Koelmans, A.A., 2018. Quality criteria for the analysis of microplastic in biota samples: a critical review. Environmental Science & Technology 52, 10230–10240. 10.1021/acs.est.8b01611

Hossain, M.A.R., Olden, J.D., 2022. Global meta-analysis reveals diverse effects of microplastics on freshwater and marine fishes. Fish and Fisheries 23, 1439–1454. 10.1111/faf.12701

Hou, L., McNeish, R., Hoellein, T.J., 2023. Egestion rates of microplastic fibres in fish scaled to in situ concentration and fish density. Freshwater Biology 68, 33–45. 10.1111/fwb.14007

Jovanović, B., 2017. Ingestion of microplastics by fish and its potential consequences from a physical perspective. Integrated Environmental Assessment and Management 13, 510–515. 10.1002/ieam.1913

Kuruvilla, M., Dell, A., Olson, A.R., Knouft, J., Grady, J.M., Forbes, J., Berdahl, A.M., 2023. The effect of temperature on fish swimming and schooling is context dependent. Oikos 2023, e09202. 10.1111/oik.09202

Lakens, D., 2017. Equivalence tests: a practical primer for t tests, correlations, and meta-analyses. Social Psychological and Personality Science 8, 355–362. 10.1177/1948550617697177

Lechner, A., Keckeis, H., Lumesberger-Loisl, F., Zens, B., Krusch, R., Tritthart, M., Glas, M., Schludermann, E., 2014. The Danube so colourful: A potpourri of plastic litter outnumbers fish larvae in Europe’s second largest river. Environmental Pollution 188, 177–181. 10.1016/j.envpol.2014.02.006

Lima, S.L., Bednekoff, P.A., 1999. Temporal variation in danger drives antipredator behavior: the predation risk allocation hypothesis. The American Naturalist 153, 649–659. 10.1086/303202

Lima, S.L., Dill, L.M., 1990. Behavioral decisions made under the risk of predation: a review and prospectus. Canadian Journal of Zoology 68, 619–640. 10.1139/z90-092

Magurran, A.E., Girling, S.L., 1986. Predator model recognition and response habituation in shoaling minnows. Animal Behaviour 34, 510–518. 10.1016/s0003-3472(86)80119-1

Mattsson, K., Ekvall, M.T., Hansson, L.-A., Linse, S., Malmendal, A., Cedervall, T., 2015. Altered Behavior, Physiology, and Metabolism in Fish Exposed to Polystyrene Nanoparticles. Environmental Science & Technology 49, 553–561. 10.1021/es5053655

McCormick, M.I., Chivers, D.P., Ferrari, M.C.O., Blandford, M.I., Nanninga, G.B., Richardson, C., Fakan, E.P., Vamvounis, G., Gulizia, A.M., Allan, B.J.M., 2020. Microplastic exposure interacts with habitat degradation to affect behaviour and survival of juvenile fish in the field. Proceedings of the Royal Society B: Biological Sciences 287, 20201947. 10.1098/rspb.2020.1947

McCormick, M.I., Fakan, E.P., Vamvounis, G., Bosshard, S., Moad, C., Smyth, E., Gatenby, P., Edmiston, J., Patel, K., Allan, B.J.M., 2023. No effects of plasticized microplastics on the body condition and reproduction of a marine fish. ICES Journal of Marine Science 80, 1267–1276. 10.1093/icesjms/fsad049

Nanninga, G.B., Pertzelan, A., Kiflawi, M., Holzman, R., Plakolm, I., Manica, A., 2021. Treatment-level impacts of microplastic exposure may be confounded by variation in individual-level responses in juvenile fish. Journal of Hazardous Materials 416, 126059. 10.1016/j.jhazmat.2021.126059

Ockenden, A., Tremblay, L.A., Dikareva, N., Simon, K.S., 2021. Towards more ecologically relevant investigations of the impacts of microplastic pollution in freshwater ecosystems. Science of The Total Environment 792, 148507. 10.1016/j.scitotenv.2021.148507

Rankin, C.H., Abrams, T., Barry, R.J., Bhatnagar, S., Clayton, D.F., Colombo, J., Coppola, G., Geyer, M.A., Glanzman, D.L., Marsland, S., McSweeney, F.K., Wilson, D.A., Wu, C.-F., Thompson, R.F., 2009. Habituation revisited: An updated and revised description of the behavioral characteristics of habituation. Neurobiology of Learning and Memory 92, 135–138. 10.1016/j.nlm.2008.09.012

Roberts, A.C., Pearce, K.C., Choe, R.C., Alzagatiti, J.B., Yeung, A.K., Bill, B.R., Glanzman, D.L., 2016. Long-term habituation of the C-start escape response in zebrafish larvae. Neurobiology of Learning and Memory 134, 360–368. 10.1016/j.nlm.2016.08.014

Roch, S., Friedrich, C., Brinker, A., 2020. Uptake routes of microplastics in fishes: practical and theoretical approaches to test existing theories. Scientific Reports 10, 3896. 10.1038/s41598-020-60630-1

Roch, S., Ros, A.F.H., Friedrich, C., Brinker, A., 2021. Microplastic evacuation in fish is particle size-dependent. Freshwater Biology 66, 926–935. 10.1111/fwb.13687

Rosenthal, S.B., Twomey, C.R., Hartnett, A.T., Wu, H.S., Couzin, I.D., 2015. Revealing the hidden networks of interaction in mobile animal groups allows prediction of complex behavioral contagion. Proceedings of the National Academy of Sciences 112, 4690–4695. 10.1073/pnas.1420068112

Salerno, M., Berlino, M., Mangano, M.C., Sarà, G., 2021. Microplastics and the functional traits of fishes: A global meta-analysis. Global Change Biology 27, 2645–2655. 10.1111/gcb.15570

Schindler, M.C., Pennington, P.C., Dell, A.I., Louison, M.J., 2025. Short-term microplastic exposure fails to affect swimming endurance or body condition in juvenile golden shiners Notemigonus crysoleucas. Canadian Journal of Zoology 103, 1–8. 10.1139/cjz-2024-0098

Scott, G.R., Sloman, K.A., 2004. The effects of environmental pollutants on complex fish behaviour: integrating behavioural and physiological indicators of toxicity. Aquatic Toxicology 68, 369–392. 10.1016/j.aquatox.2004.03.016

Sosna, M.M.G., Twomey, C.R., Bak-Coleman, J., Poel, W., Daniels, B.C., Romanczuk, P., Couzin, I.D., 2019. Individual and collective encoding of risk in animal groups. Proceedings of the National Academy of Sciences 116, 20556–20561. 10.1073/pnas.1905585116

Temizer, I., Donovan, J.C., Baier, H., Semmelhack, J.L., 2015. A Visual Pathway for Looming-Evoked Escape in Larval Zebrafish. Current Biology 25, 1823–1834. 10.1016/j.cub.2015.06.002

Tosetto, L., Williamson, J.E., Brown, C., 2017. Trophic transfer of microplastics does not affect fish personality. Animal Behaviour 123, 159–167. 10.1016/j.anbehav.2016.10.035

von Krogh, K., Higgins, J., Saavedra Torres, Y., Mocho, J.-P., 2021. Screening of anaesthetics in adult zebrafish (Danio rerio) for the induction of euthanasia by overdose. Biology 10, 1133. 10.3390/biology10111133

Werner, E.E., Gilliam, J.F., Hall, D.J., Mittelbach, G.G., 1983. An experimental test of the effects of predation risk on habitat use in fish. Ecology 64, 1540–1548. 10.2307/1937508

Xiong, X., Tu, Y., Chen, X., Jiang, X., Shi, H., Wu, C., Elser, J.J., 2019. Ingestion and egestion of polyethylene microplastics by goldfish (Carassius auratus): influence of color and morphological features. Heliyon 5, e03063. 10.1016/j.heliyon.2019.e03063

