## Supplementary Material for "Spatial avoidance and escape suppression in golden shiner shoals, with no detectable microplastic effect"

Table S1. The startle decline under other models and startle rules. Each row gives the startles scored (of 1404 fish-looms), the odds ratio per loom across looms A to E with the likelihood ratio $P$, loom F against looms E and A (odds ratios with uncorrected $P$ values), and the percentage of 15-s windows away from the looms in which a startle was scored. Blank cells were not fitted. Notes follow the table.

| Model or rule | Startles scored | Odds ratio per loom (95% CI) | $P$ | Loom F against loom E | Loom F against loom A | Away from looms (%) |
|---|---|---|---|---|---|---|
| Main analysis: 10 BL/s, beta-binomial | 407 | 0.90 (0.82 to 0.995) | 0.040 | 0.96 (0.61 to 1.50), $P = 0.86$ | 0.63 (0.40 to 0.97), $P = 0.034$ | 1.3 |
| Binomial counts | 407 | 0.90 (0.82 to 0.99) | 0.024 | | | 1.3 |
| Binomial counts with an observation-level random effect | 407 | 0.90 (0.81 to 0.99) | 0.030 | | | 1.3 |
| Settling check: pre-loom position and speed as covariates | 407 | 0.92 (0.83 to 1.01) | 0.089 | | | 1.3 |
| Kuruvilla window: 1.67 s either side of full expansion | 386 | 0.90 (0.81 to 0.99) | 0.028 | 1.01 (0.64 to 1.59), $P = 0.96$ | 0.63 (0.41 to 0.98), $P = 0.039$ | 1.3 |
| Tracking check: startles that depended on a doubtful tracking frame removed | 369 | 0.91 (0.82 to 1.002) | 0.054 | 0.93 (0.58 to 1.48), $P = 0.75$ | 0.61 (0.39 to 0.96), $P = 0.032$ | |
| Two consecutive frames above 10 BL/s | 127 | 0.79 (0.68 to 0.92) | 0.002 | 1.51 (0.71 to 3.21), $P = 0.28$ | 0.53 (0.28 to 1.002), $P = 0.051$ | 0.2 |
| Per-fish rule: 3 consecutive frames above each fish's own 99th percentile of undisturbed speed | 877 | 0.89 (0.80 to 1.001) | 0.051 | 0.83 (0.50 to 1.40), $P = 0.49$ | 0.53 (0.31 to 0.91), $P = 0.021$ | 13.5 |

The beta-binomial had the lowest AIC (924.4; binomial 926.1; with an observation-level random effect 926.3), and the binomial rows keep the design terms (without them, odds ratio 0.90, $P = 0.024$). For the Kuruvilla window, the rate in windows of the same length was 0.50% in the undisturbed period and 0.24% after loom A. The rate away from the looms was not recomputed for the tracking check. For looms A to E, the two-frame model was binomial without test day (the beta-binomial reached the binomial limit, and the test-day variance was zero), the two-frame model of all six looms was beta-binomial without test day, and both per-fish models had no tank term (variance zero). The per-fish rate away from the looms is high partly by construction, since each threshold comes from the undisturbed period. No model or rule supported a decline that levels off (ΔAIC, steady minus the better levelling-off description: 0.35 for the main analysis, −0.68 for the Kuruvilla window, 1.06 for two frames, and 1.99 for the per-fish rule).

Table S2. Change across looms A to E for each measure taken at every loom, and loom F after the pause. Values are ΔAIC against the best-supported description (0 marks the best), and the letter after a breakpoint value is the loom at which the decline stops. Floor gives the loom from which a response is level, where supported. The last three columns give uncorrected $P$ values for loom F against loom E, loom A, and the floor (looms C to E).

| Measure | No change | Steady | Exponential | Breakpoint | Separate values | Floor | F vs E, $P$ | F vs A, $P$ | F vs floor, $P$ |
|---|---|---|---|---|---|---|---|---|---|
| Startle probability | 2.6 | 0.4 | 0.0 | 0.0 (C) | 3.6 | none | 0.86 | 0.034 | |
| Escape speed | 8.6 | 2.7 | 0.4 | 0.0 (C) | 3.1 | C | 1.00 | 0.005 | 0.99 |
| Escape acceleration | 0.1 | 0.2 | 0.0 | 0.0 (B) | 3.8 | none | 0.79 | 0.26 | |
| Nearest-neighbour distance during loom | 0.0 | 0.1 | 2.1 | 2.9 (D) | 1.5 | none | 0.75 | 0.37 | |
| Alignment during loom | 0.0 | 1.7 | 3.6 | 3.4 (C) | 7.2 | none | 0.098 | 0.043 | |
| Convex hull area during loom | 0.2 | 0.0 | 2.0 | 2.9 (D) | 3.0 | none | 0.64 | 0.38 | |
| Position before loom | 7.1 | 0.0 | 2.0 | 3.3 (D) | 4.9 | none | 0.034 | 0.25 | |
| Position during loom | 1.1 | 0.1 | 0.2 | 0.0 (C) | 3.8 | none | 0.71 | 0.21 | |
| Position after loom | 4.2 | 0.0 | 2.0 | 3.4 (D) | 5.1 | none | 0.61 | 0.030 | |
| Mean speed before loom (not in Table 1) | 2.4 | 0.0 | 2.1 | 2.9 (D) | 4.2 | none | 0.80 | 0.11 | |
| Mean speed during loom (not in Table 1) | 2.1 | 0.8 | 0.8 | 0.0 (C) | 3.5 | none | 0.52 | 0.037 | |
| Mean speed after loom (not in Table 1) | 2.3 | 0.6 | 1.5 | 0.0 (C) | 2.2 | none | 0.91 | 0.18 | |

For the loom F comparisons, the correlation structure with the lowest AIC was kept: first-order autoregressive for escape speed, position before the loom, and the three mean speeds; Ornstein-

Uhlenbeck for nearest-neighbour distance, convex hull area, and position during and after the loom; and compound symmetry for startle probability, escape acceleration, and alignment.

Table S3. Startle threshold. For each threshold, the table gives the percentage of 15-s windows in which a fish exceeded the threshold, in the startle window of a loom and away from the looms, and startle probability at looms A, E, and F. The odds ratio per loom and $P$ describe the decline across looms A to E, and ΔAIC is that of a steady decline minus the better description that levels off (breakpoint loom in parentheses), so positive values favour levelling off. The last two columns compare loom F with looms E and A (odds ratio and uncorrected $P$).

| Threshold (BL/s) | Loom windows (%) | Away from looms (%) | Startle at A, E, F | Odds ratio per loom (95% CI) | $P$ | ΔAIC | F vs E | F vs A |
|---|---|---|---|---|---|---|---|---|
| 6 | 52.1 | 5.2 | 0.56, 0.51, 0.53 | 0.95 (0.86 to 1.05) | 0.35 | −1.1 (B) | 1.06, $P = 0.80$ | 0.86, $P = 0.52$ |
| 8 | 40.9 | 2.7 | 0.46, 0.38, 0.42 | 0.93 (0.84 to 1.02) | 0.12 | −1.2 (C) | 1.18, $P = 0.45$ | 0.86, $P = 0.49$ |
| 10 | 29.0 | 1.3 | 0.36, 0.27, 0.27 | 0.90 (0.82 to 0.995) | 0.040 | +0.4 (C) | 0.96, $P = 0.86$ | 0.63, $P = 0.034$ |
| 12 | 19.5 | 0.64 | 0.24, 0.18, 0.20 | 0.90 (0.81 to 1.01) | 0.069 | +0.2 (C) | 1.06, $P = 0.81$ | 0.73, $P = 0.21$ |
| 15 | 8.5 | 0.19 | 0.11, 0.07, 0.10 | 0.90 (0.76 to 1.05) | 0.18 | −1.4 (C) | 1.33, $P = 0.43$ | 0.88, $P = 0.70$ |

Table S4. Red particles by processing batch. Each cell gives the fish holding at least one particle of that type, out of the fish examined in that batch, with the number of particles in parentheses. Batches are labelled by the day the fish were examined. Each batch was dissolved the day before (no dissolution date was recorded for five fish).

| Particle | Batch | Control | Fragment | Fibre | Both |
|---|---|---|---|---|---|
| Fragments | 1 (7 June) | 5/12 (57) | 6/12 (16) | 3/12 (8) | 3/11 (43) |
| | 2 (8 June) | 0/19 (0) | none tested | 0/8 (0) | 2/13 (3) |
| | 3 (13 June) | 0/15 (0) | 4/14 (12) | 0/10 (0) | 1/11 (1) |
| | 4 (14 June) | 1/14 (1) | 3/16 (12) | 1/9 (1) | 1/19 (9) |
| | 5 (15 June) | none tested | 3/18 (7) | 0/15 (0) | 0/3 (0) |
| Fibres | 1 (7 June) | 3/12 (3) | 1/12 (1) | 6/12 (10) | 2/11 (3) |
| | 2 (8 June) | 5/19 (7) | none tested | 2/8 (3) | 3/13 (5) |
| | 3 (13 June) | 0/15 (0) | 3/14 (5) | 4/10 (6) | 2/11 (3) |
| | 4 (14 June) | 1/14 (1) | 2/16 (3) | 3/9 (4) | 2/19 (2) |
| | 5 (15 June) | none tested | 2/18 (2) | 5/15 (14) | 0/3 (0) |

Table S5. Microplastics associated with each fish, by treatment. Each row compares an exposed group with the control group in the share of fish holding at least one red particle of the type named. The mixed model and the exact test use the batches that held both groups (Batches), and the permutation test uses every batch (batches 2 to 5 in the sensitivity rows). Count rate ratios compare the number of red particles per fish. Blank cells were not fitted.

| Analysis | Particle and groups | Batches | Fish holding the particle (group; control) | Mixed model odds ratio (95% CI) | *P* | Exact test odds ratio (95% CI) | *P* | Permutation *P* | Count rate ratio (95% CI) | *P* |
|---|---|---|---|---|---|---|---|---|---|---|
| Main analysis | Fibres: fibre group against control | 1 to 4 | 15/39; 9/60 | 3.59 (1.36 to 10.0) | 0.012 | 3.39 (1.18 to 10.4) | 0.015 | 0.010 | 3.33 (1.49 to 8.20) | 0.004 |
| | Fragments: fragment group against control | 1, 3, 4 | 13/42; 6/41 | 3.08 (0.99 to 10.8) | 0.052 | 2.95 (0.83 to 12.0) | 0.097 | 0.063 | 4.17 (0.77 to 32.8) | 0.098 |
| | Fibres: both group against control | 1 to 4 | 9/54; 9/60 | 1.25 (0.40 to 4.26) | 0.68 | 1.24 (0.39 to 3.97) | 0.79 | 0.72 | 1.57 (0.60 to 4.46) | 0.36 |
| | Fragments: both group against control | 1 to 4 | 7/54; 6/60 | 1.38 (0.39 to 5.03) | 0.62 | 1.36 (0.33 to 5.84) | 0.76 | 0.65 | 5.10 (0.78 to 60.5) | 0.11 |
| | Any red particle: both group against control | 1 to 4 | 14/54; 13/60 | 1.40 (0.55 to 3.58) | 0.48 | 1.38 (0.50 to 3.84) | 0.50 | 0.57 | | |
| Sensitivity: first batch set aside | Fibres: fibre group against control | 2 to 4 | 9/27; 6/48 | 3.91 (1.20 to 13.9) | 0.024 | 3.68 (0.99 to 15.1) | 0.034 | 0.016 | 3.55 (1.22 to 13.7) | 0.021 |
| | Fragments: fragment group against control | 3, 4 | 7/30; 1/29 | 8.59 (1.38 to 167) | 0.027 | 8.07 (0.94 to 384) | 0.054 | 0.11 | 23.9 (2.67 to 542) | 0.006 |
| | Fibres: both group against control | 2 to 4 | 7/43; 6/48 | 1.58 (0.46 to 5.64) | 0.46 | 1.56 (0.39 to 6.52) | 0.54 | 0.49 | 1.83 (0.56 to 7.00) | 0.31 |
| | Fragments: both group against control | 2 to 4 | 4/43; 1/48 | 4.91 (0.67 to 99.3) | 0.12 | 4.68 (0.44 to 239) | 0.19 | 0.19 | 15.1 (0.999 to 760) | 0.050 |
| | Any red particle: both group against control | 2 to 4 | 9/43; 7/48 | 1.79 (0.58 to 5.77) | 0.31 | 1.75 (0.50 to 6.47) | 0.40 | 0.44 | | |

In every mixed model except fibres in the both group of the main analysis (tank standard deviation 0.20 on the logit scale), the tank and shoal variances were estimated at zero, so those odds ratios equal those of a logistic regression on fish with batch.

Table S6. Treatment comparison for each of the 20 behavioural measures. $\chi^2$ and df give the likelihood ratio test for treatment, $P$ is the uncorrected $P$ value of that test, and the last two columns give that value corrected across the 20 measures by the Holm and the Benjamini and Hochberg procedures.

| Measure | Period | $\chi^2$ | df | $P$ | Holm $P$ | BH $P$ |
| --- | --- | --- | --- | --- | --- | --- |
| Swimming speed | Undisturbed period | 3.95 | 3 | 0.27 | 1.00 | 0.96 |
| Activity | Undisturbed period | 3.26 | 3 | 0.35 | 1.00 | 0.96 |
| Burst speed | Undisturbed period | 10.27 | 3 | 0.016 | 0.33 | 0.33 |
| Burst acceleration | Undisturbed period | 6.01 | 3 | 0.11 | 1.00 | 0.86 |
| Nearest-neighbour distance | Undisturbed period | 0.35 | 3 | 0.95 | 1.00 | 0.96 |
| Alignment | Undisturbed period | 1.18 | 3 | 0.76 | 1.00 | 0.96 |
| Convex hull area | Undisturbed period | 1.40 | 3 | 0.71 | 1.00 | 0.96 |
| Time near the wall | Undisturbed period | 1.41 | 3 | 0.70 | 1.00 | 0.96 |
| Distance from the centre | Undisturbed period | 1.69 | 3 | 0.64 | 1.00 | 0.96 |
| Position on the stimulus axis | Undisturbed period | 1.27 | 3 | 0.74 | 1.00 | 0.96 |
| Startle probability | Each loom | 0.98 | 3 | 0.81 | 1.00 | 0.96 |
| Latency to first startle | Each loom | 0.73 | 3 | 0.87 | 1.00 | 0.96 |
| Escape speed | Each loom | 3.45 | 3 | 0.33 | 1.00 | 0.96 |
| Escape acceleration | Each loom | 2.95 | 3 | 0.40 | 1.00 | 0.96 |
| Nearest-neighbour distance during loom | Each loom | 1.37 | 3 | 0.71 | 1.00 | 0.96 |
| Alignment during loom | Each loom | 5.66 | 3 | 0.13 | 1.00 | 0.86 |
| Convex hull area during loom | Each loom | 1.50 | 3 | 0.68 | 1.00 | 0.96 |
| Position before loom | Each loom | 0.43 | 3 | 0.93 | 1.00 | 0.96 |
| Position during loom | Each loom | 0.32 | 3 | 0.96 | 1.00 | 0.96 |
| Position after loom | Each loom | 0.64 | 3 | 0.89 | 1.00 | 0.96 |

Table S7. Treatment and the change across looms. Each test compares models with and without the treatment term shown, by likelihood ratio test, for startle probability, escape speed, and position before the loom. Holm *P* is corrected across the 12 tests.

| Measure | Test | $\chi^2$ | df | *P* | Holm *P* |
| --- | --- | --- | --- | --- | --- |
| Startle probability | Treatment by loom, steady change across looms A to E | 0.62 | 3 | 0.89 | 1.00 |
| | Treatment by loom, looms A to F as six levels | 14.23 | 15 | 0.51 | 1.00 |
| | Treatment at loom F alone | 7.73 | 3 | 0.052 | 0.62 |
| | Treatment by change from loom E to loom F | 5.90 | 3 | 0.12 | 1.00 |
| Escape speed | Treatment by loom, steady change across looms A to E | 1.60 | 3 | 0.66 | 1.00 |
| | Treatment by loom, looms A to F as six levels | 12.27 | 15 | 0.66 | 1.00 |
| | Treatment at loom F alone | 3.99 | 3 | 0.26 | 1.00 |
| | Treatment by change from loom E to loom F | 5.66 | 3 | 0.13 | 1.00 |
| Position before loom | Treatment by loom, steady change across looms A to E | 1.85 | 3 | 0.60 | 1.00 |
| | Treatment by loom, looms A to F as six levels | 19.28 | 15 | 0.20 | 1.00 |
| | Treatment at loom F alone | 4.66 | 3 | 0.20 | 1.00 |
| | Treatment by change from loom E to loom F | 4.51 | 3 | 0.21 | 1.00 |

The half-width of each 95% confidence interval on a difference in steady change between an exposed group and the control group was 1.8 to 2.7 times the common steady change, so differences as large as the decline across looms A to E cannot be excluded.

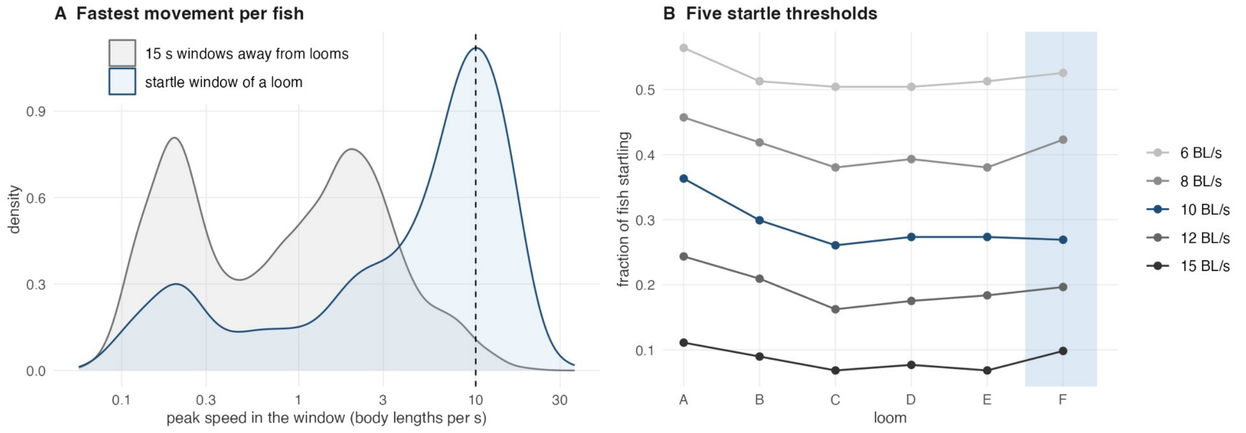


Figure S1. The startle threshold. (A) Peak speed of each fish in 15-s windows away from the looms (grey, 22 065 fish-windows) and in the startle window of each loom (blue, 1404 fish-looms). The dashed line marks the 10 BL/s used to score a startle. (B) Startle probability across the six looms scored at five thresholds, with the threshold used in the main text in blue and loom F, after the pause, shaded.

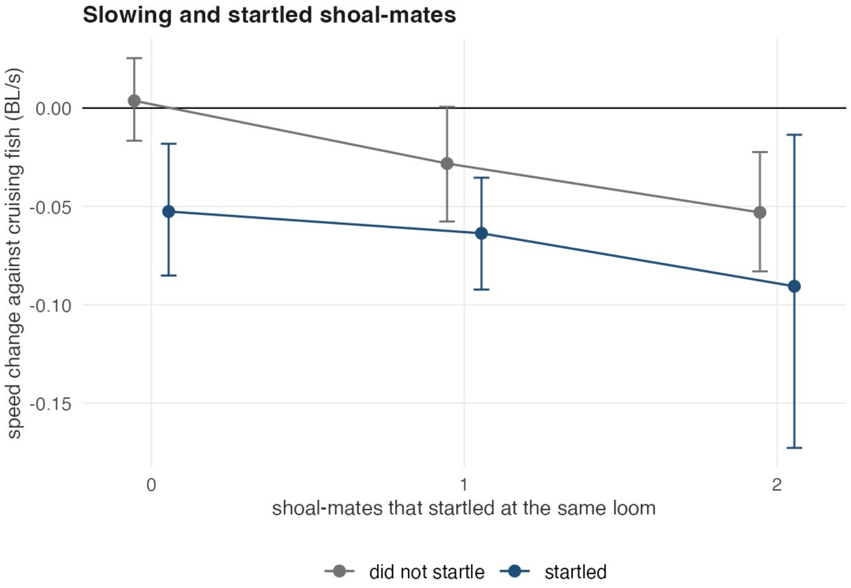


Figure S2. Slowing after a loom by the number of shoal-mates that startled. Change in mean speed 40 to 100 s after full expansion, against a fish that cruised at the same loom from the same starting speed as in Figure 4B, for fish that did not startle (grey) and fish that startled (blue), by the number of shoal-mates that exceeded 10 BL/s at the same loom (looms A to E). Points are means of tank means with 95% intervals from resampling tanks; 480, 268, and 78 fish-looms without a startle and 134, 156, and 54 with one, for 0, 1, and 2 shoal-mates. Lines join the points, and the interval for fish that startled with two startled shoal-mates rests on 16 tanks.
